# MYB87 regulates cell wall remodeling and imparts immunity against *Ralstonia solanacearum* in an oligosaccharide-dependent manner

**DOI:** 10.64898/2026.12.02.770963

**Authors:** Bhagwat Prasad Dewangan, Sanjoy Das, Rahul Kumar, Vengadesan Krishnan, Gopaljee Jha, Prashant Anupama-Mohan Pawar

**Affiliations:** Regional Centre for Biotechnology, NCR Biotech Science Cluster, 3^rd^ Milestone Faridabad Gurgaon Expressway, Faridabad-121001, Haryana, India; BRIC-National Institute of Plant Genome Research, Aruna Asaf Ali Marg, P.O. Box No. 10531, New Delhi – 110 067, India

**Keywords:** DAMP signalling, cell wall remodelling, lignification and ROS

## Abstract

Cell wall-derived oligosaccharides (OS) act as damage-associated molecular patterns (DAMPs) that trigger transcriptional reprogramming of cell wall- and defence-related responses. However, the transcriptional regulators linking OS signalling to these processes remain poorly characterised. Here, we investigated the previously uncharacterised OS-inducible transcription factor MYB87 and established its role in cell wall remodelling and immunity. Xylooligosaccharides (XOS) with varying degrees of polymerisation activated the *MYB87* promoter and induced *MYB87* expression. MYB87 was preferentially expressed in vascular tissues, particularly the xylem, and in developing lateral root primordia. MYB87 localised to the nucleus, and modulation of its activity influenced root and root hair development. Transcriptomic analyses of MYB87-overexpressing and *myb87* plants indicated that MYB87 regulates genes involved in lignin polymerisation, reactive oxygen species (ROS) metabolism, and immunity. Transactivation, molecular docking, and electrophoretic mobility shift assays demonstrated that MYB87 directly regulates cell wall- and defence-associated genes. Consistent with these molecular changes, MYB87 overexpression enhanced ROS accumulation, lignification, and resistance to the vascular pathogen *R. solanacearum*, whereas *myb87* mutants showed reduced ROS accumulation and lignification and increased susceptibility. In addition, during infection, matrix polysaccharide integrity was better maintained in MYB87-overexpressing lines than in *myb87* mutants as revealed by immunolabeling with glycan specific antibodies. Elicitors derived from plants with altered MYB87 expression, both before and after infection, dynamically modulated *MYB87* promoter activity. Overall, our findings identify oligosaccharide-dependent regulation of MYB87 and its downstream targets as a mechanism that maintains cell wall integrity, modulates ROS metabolism, and potentially regulates plant immunity.

## Introduction

The plant cell wall is a dynamic extracellular matrix that provides mechanical support while continuously integrating developmental and environmental information to remodel itself (Barnes and Anderson 2018). Beyond their structural functions, perturbations of cell-wall polymers can generate polysaccharide-derived fragments that act as damage-associated molecular patterns (DAMPs), playing a vital role in modulation of plant immunity (Bacete et al. 2018; Wan et al. 2021). Additionally, DAMPs signalling might contribute to maintaining the plant cell wall integrity (Dewangan et al. 2023; Sharma et al. 2026). The DAMP dependent immunity and cell wall integrity related responses can be governed by biological activity of cell-wall-derived oligosaccharides, that can be determined by the structural characteristics associated of the glycans. These includes the identity of the polymer, degree of polymerisation, and substitution pattern present in the backbone (Barghahn et al. 2021; Chaube et al. 2022; Giovannoni et al. 2025). In particular, oligosaccharide XA3XX derived from arabinoxylan can function as DAMPs and it rapidly induces an influx of Ca^2+^ ions, increases reactive oxygen species (ROS) levels, activates mitogen-activated protein kinases (MAPKs), and upregulates pattern-triggered immunity (PTI) marker genes. Prior application of the XA3XX makes tomato resistant to *P. syringae* pv. tomato DC3000 and pepper to *Sclerotinia sclerotiorum* (Mélida et al. 2020). Other oligosaccharides, such as xyloglucan oligosaccharides including heptamaloxyloglucan (XG7), likewise induce expression PTI-related genes, promote callose deposition, and increase the production of antimicrobial phytoalexins. These responses help to confer resistance in both grapevine and *A. thaliana* against *Botrytis cinerea* (Claverie et al. 2018). When cellobiose is applied to the leaves or roots, it causes the increased expression of PTI-related genes and boosts the activity of β-1,3-glucanase and antioxidant enzymes, thus enhancing the defence of lettuce against *B. cinerea* (He et al. 2023). Oligogalacturonides (OGs) also activate defence genes thereby supporting resistance to both bacterial and necrotrophic fungal pathogens (Gramegna et al. 2016; Voxeur et al. 2019). Recent studies revealed that combination of different oligosaccharides can trigger common and specific immune responses. For instance, a mixture of cello oligosaccharides, xylo oligosaccharides and chito oligosaccharides treatment to plants strongly activates MAPK phosphorylation, ROS production and callose deposition; improves resistance to *Fusarium oxysporum* and *Botrytis cinerea* in cucumber (Pring et al. 2025). Similarly, spraying a mixture of oligosaccharides at a different concentration before infection strengthens local defence, thereby providing tomato plants with better protection against powdery mildew (*Oidium neolycopersici*) (Pring et al. 2023). However, mechanistic understanding of DAMPs perception and activation downstream immunity signalling is still unclear.

The detection or sensing of DAMPs or changes is carried out by plasma membrane receptors, for example the wall-associated kinases (WAK1 to WAK5), the *CATHARANTHUS ROSEUS* RLK1-like (CrRLK1L) receptors, which include THESEUS1 (THE1) and FERONIA (FER), and the leucine-rich repeat–malectin (LRR-MAL) receptors such as IGP1/CELLO-OLIGOMER RECEPTOR KINASE 1 (IGP1/CORK1), IGP3 and IGP4 (Bacete et al. 2022; Gemma et al. 2024a). The WAKs bind to pectic components and therefore detect changes in pectin status, whereas THE1 and FER participate in sensing changes in cell wall integrity and responding to extracellular signals (Cheung 2024; Cheung and Wu 2011; Kohorn and Kohorn 2012). Recently, IGP1/CORK1, IGP3 and IGP4 have been identified as receptors for the cell wall-derived glycans, such as xylo- and cello-oligosaccharides. The detection of these glycans is associated with Ca^2+^ influx, with the production of ROS, the activation of MAPK signalling pathways and the induction of immune-related genes (Gemma et al. 2024b; Jiménez-sandoval et al. 2025). Further structural studies have shown that the extracellular LRR-MALectin domain of IGP1/CORK1 binds specifically to cellotriose, a cellulose-derived oligosaccharide, thus providing direct molecular evidence that a plant receptor is able to recognise a glycan derived from the cell wall and trigger damage-associated signalling (Sandoval et al. 2026). However, how the perception of wall-derived oligosaccharides is translated into sustained transcriptional reprogramming thereby altering cell-wall architecture and immunity remains poorly understood. This surveillance mechanism is very important during infection and invasions by vascular pathogens. For instance, the soil-borne vascular pathogen *Ralstonia solanacearum* colonises xylem vessels and induces bacterial wilt through the secretion of cell wall-degrading enzymes (CWDEs). These enzymes degrade vascular cell wall polysaccharides, generating specific oligosaccharides that may act as damage-associated molecular patterns (DAMPs) and function as early warning signals during infection (Chachar et al. 2025; Kumar et al. 2013). In addition to triggering temporary immune reactions, oligosaccharides derived from the cell wall particularly xylo-oligosaccharides (XOS) act as dynamic regulators of root morphology, the amount of biomass accumulated, and the remodelling of the apoplastic cell wall. When XOS is applied to plant roots in vitro by drenching or applied to the leaves it can affect the development of the root system and the dynamics of biomass. In lettuce, externally applied XOS causes significant changes in root morphology, increasing total root length, root volume, and root surface area, primarily due to the selective elongation of lateral and adventitious roots (Kong et al. 2024). Likewise, certain oligosaccharides derived from pectin and hemicellulose, such as oligosaccharin stimulate the formation of adventitious root primordia and vascular differentiation through the targetting regulation of the transcriptome of enzymes involved in cell wall remodelling and redox signalling (Larskaya et al. 2020).

At the cellular level, the biological effect of XOS may be determined by its degree of polymerisation (DP). XOS variants with a high DP, such as xylotetraose (XOSD, DP4), not only promote root system development, accumulate the above ground biomass but also lead to transcriptional reprogramming of several biological pathways (Wang et al. 2025). Analysis of the MapMan and KEGG pathways showed that XOSD strongly activates pathways associated with biotic stress, and upregulation of genes involved in the biosynthesis of cell wall components, suberin, cutin, and the turnover of matrix polysaccharides (β-glucosidase and β-fructofuranosidase) (Kong et al. 2024; Wang et al. 2025), On the other hand, low-DP XOS, such as xylobiose, acts as a DAMP alters cell wall composition and growth hormone levels (Dewangan et al. 2023). Furthermore, low-DP XOS mainly upregulates genes related to basal immunity, thus showing the different mechanisms used by low- and high-DP XOS in modulating growth and immunity-related processes (Dewangan et al. 2023; Wang et al. 2025). However, the way XOS variants with different DPs are recognised and converted by specific transcription factors to coordinate the structural reinforcement of the cell wall and vascular immunity against soil-borne pathogens has not yet been fully understood.

The ability of plants to adapt to environmental stress relies on transcriptional networks that coordinate cell wall remodelling and reinforcement. Several transcription factor families regulate secondary cell wall (SCW) formation, with NAC-domain proteins acting as master regulators. VASCULAR-RELATED NAC-DOMAIN 6 and 7 (VND6/VND7) and SECONDARY WALL-ASSOCIATED NAC DOMAIN 1 (SND1) directly activate downstream R2R3-MYB transcription factors, including MYB46 and MYB83, thereby orchestrating xylem development and SCW biosynthesis in response to both developmental and environmental signals. Moreover, MYB46 links cell wall remodelling with the deposition of cuticle wax and cutin and activates osmotic stress signalling to strengthen structural defence while still maintaining tolerance to abiotic stress (Chen et al. 2019; Jin et al. 2025). Other MYB proteins, such as MYB15, directly increase the expression of targets in the monolignol pathway when pathogen invasion occurs in order to promote lignification, while MYB36 is specifically needed for the formation of the Casparian strip by causing the local assembly of endodermal barriers through *CASP1* (Chezem et al. 2017; Kamiya et al. 2015). In addition to NAC and MYB proteins, WRKY transcription factors are involved in cell wall sensing during immune responses. However, the exact mechanism by which oligosaccharide signals regulate stress-responsive transcription factors remains unclear. For instance, the disaccharide cellobiose, which is derived from cellulose, selectively induces the transcription of WRKY30, even though cellobiose does not cause typical DAMP responses like the accumulation of ROS or the deposition of callose (de Azevedo Souza et al. 2017). This indicates that different cell wall-derived oligosaccharides trigger distinct and highly specialised transcriptional programmes.

Therefore, we studied MYB87 transcription factor that responds directly to *in vitro and in vivo* xylo-oligosaccharide (XOS) signalling. The promoter of MYB87 is activated after several elicitor treatment and more specifically respond to XOS application. Loss and gain of function MYB87 plants revealed that it can regulate root system architecture and orchestrates broad transcriptomic programs involved in cell wall organisation, matrix-polysaccharide remodelling, reactive oxygen species (ROS) metabolism, and defence cascades. The transient transactivation and promoter-binding assays indicated that MYB87 directly targets genes involved in lignin polymerisation, pectin and hemicellulose modification, and ROS production. Overexpression of MYB87 increases lignin deposition during infection, while its loss reduces lignification, showing that MYB87 positively regulates cell wall reinforcement. These changes led to improved immunity against *R. solanacearum,* a root borne pathogen. Further, the soluble fractions produced during infection strongly activates the MYB87 promoter, indicating that signals derived from the cell wall associated with infection contribute to MYB87 activation. MYB87 then promotes lignification and coordinates changes in the polysaccharides to strengthen the cell wall and enhance disease resistance.

## Materials and methods

### Plant growth conditions

*A. thaliana* ecotype Columbia-0 (Col-0) and *N. benthamiana were used for all* the experiments. Plants were grown in a Conviron walk-in growth chamber under a 14-h light and 10-h dark cycle at 22°C. *A. thaliana* plants were selected at specific developmental stages, including 10- and 14-day-old seedlings and 4- and 6-week-old plants, as required by the experiment. Five-week-old *N. benthamiana* plants were used for transient expression assays.

### Seed germination on MS media and root measurement

Seeds were sterilised in 70% ethanol, dehydrated in 100% ethanol, and then placed on half-strength Murashige and Skoog (MS) plates. MS salts (containing CaCl_2_, vitamins, and sucrose; no agar; PT099, HiMedia, India) were dissolved in Milli-Q water and pH was adjusted to 5.8, and 0.8% phytoagar (PCT0901, HiMedia, India) was incorporated to solidify the medium. Plates were incubated in the dark at 4°C for 2 days before transfer to light conditions in a growth chamber. Root length and root hair length of 10-day-old seedlings were quantified using ImageJ software.

### Phylogenetic analysis of MYB87 homologues

MYB87 homologues were identified according to the classification of R2R3-MYB transcription factors (Dubos et al. 2010). The full-length amino acid sequence of MYB87 from *A. thaliana* was obtained from the Arabidopsis information resource (TAIR10) and used as a query in a BLASTP search against the *A. thaliana* reference proteome (Phytozome database, https://phytozome-next.jgi.doe.gov). Six putative MYB87 homologues were identified based on amino acid sequence similarity, and their full-length protein sequences were retrieved for further analysis. Protein sequences were aligned using the MUSCLE algorithm to evaluate sequence conservation and divergence among the MYB87 homologues. The aligned sequences were subjected to phylogenetic analysis using MEGA11. The phylogenetic tree was constructed using the maximum likelihood method, and tree reliability was assessed with 1000 bootstrap replicates. Bootstrap support values are indicated at the respective nodes.

### Cloning and generation of AtMYB87 reporter, overexpression and CRISPR lines

The MYB87 promoter region was identified using PLANTPAN. A 1500 bp upstream promoter (transcription activation site) fragment and 100 bp from the 5’ UTR (total 1600 bp) were amplified using PCWL-939 (FP) and PCWL-940 (RP) primers. The MYB87 coding sequence (CDS) was amplified from *A. thaliana* root cDNA with gene-specific PCWL-977 (FP) and PCWL-978 (RP). The amplified PCR product was first cloned into the entry pENTR D-TOPO vector (K240020, Invitrogen, Canada), and then the promoter was further cloned into pKGWFS7, which contains the glucuronidase (GUS) reporter gene and the gene was cloned into pSITE-2CA, containing an N-terminal GFP tag, using Gateway LR Clonase II enzyme mix (11791, Invitrogen, Canada). Following transformation into Top10 *E. coli* competent cells, confirmed clones were introduced into GV3101 *A. tumefaciens*. To generate CRISPR/Cas9 knockout lines, the spacer sequences were identify using the CRISPOR tool (https://crispor.gi.ucsc.edu/) and the Spacer 1 (PCWL-1092 and PCWL-1093) and Spacer 2 (PCWL-1094 and PCWL-1095) were designed. The corresponding forward and reverse oligonucleotides were annealed and cloned into the pHEE401E CRISPR/Cas9 vector (Wang et al. 2015). For primer annealing, 1 µL each of 100 mM forward and reverse primers, 1 µL T4 polynucleotide kinase (PNK), 1 µL DNA ligase buffer, and 6 µL nuclease-free water were mixed and incubated at 37°C for 30 min, followed by 95°C for 1 min at a ramp rate of 0.1°C/s and 25°C for 5 min. The annealed oligonucleotides were diluted 1:24 and used for Golden Gate assembly with 2 µL of the diluted annealed product, 2 µL (100 ng) of the pHEE401E vector, 1.5 µL DNA ligase buffer, 1.5 µL 10× BsaI buffer, 1 µL BsaI restriction enzyme (NEB), 1 µL T4 DNA ligase, and 6 µL nuclease-free water. The Golden Gate assembly reaction was incubated at 37°C for 5 h, followed by 50°C for 5 min and 80°C for 5 min. The assembled plasmid constructs were transformed into chemically competent *E. coli* TOP10 cells, and positive clones were identified and confirmed before being introduced into *Agrobacterium tumefaciens* strain GV3101 for subsequent transformation of *A. thaliana*.

### Elicitor treatment

*A. tumefaciens* harbouring pMYB87::GFP-GUS was grown in LB broth for 48 h, then harvested, and resuspended in the 10 mM MES buffer containing 10 mM MgCl_2_ and 50 μM acetosyringone (RM9145, HiMedia, India). The suspension was adjusted to an optical density of 0.4 and incubated for 4 h at room temperature. The bacterial suspension was then used to infiltrate into leaves of 4-week-old *A. thaliana* and *N. benthamiana* plants, which were maintained under optimal conditions for 48 h. Elicitors, 100 μM each of xylobiose (XB) (O-XBI, Megazyme, Ireland), xylotetraose (XT) (O-XTE, Megazyme, Ireland), xylohexaose (XH) (O-XHE, Megazyme, Ireland), cellobiose (CB) (985294, SRL, India) and arabinoxyl-xylobiose (A3X) (O-AX3, Megazyme, Ireland), were applied, with a mock treatment using distilled water as a control. Leaf disks from treated areas were collected after 30 min and incubated in GUS solution containing X-Glucurono sodium salt (MB089, HiMedia, India), 50 mM sodium phosphate buffer, 100 mM potassium ferricyanide (GRM1034, HiMedia, India), 100 mM potassium ferrocyanide trihydrate (GRM1048, HiMedia, India), and 0.1% Triton. Samples were incubated overnight at 37°C. Destaining was performed using ethanol and acetic acid (3:1) until the colour was removed. Images were captured using a light microscope.

### The tissue-specific expression of MYB87 in stable promoter GUS lines of MYB87

Stable pMYB87::GFP-GUS transgenic lines were generated in *A. thaliana* using the floral dip method. Tissue-specific expression was observed in roots and leaves of 10-day-old seedlings, mature leaves of 4-week-old plants, and stems and flowers of 6-week-old seedlings. Samples were incubated in GUS solution, then destained, and images were acquired with a light microscope (Rastogi et al. 2025).

### Subcellular localization

Agrobacterium cells containing *35S::GFP-AtMYB87* were cultured at 28°C and resuspended in infiltration medium (10 mM MES buffer, 10 mM MgCl₂, pH 5.6). The optical density was adjusted to 0.4 and cells were activated with 50 *µ*M acetosyringone (RM9145, HiMedia, India) for 4 h. The suspension was infiltrated into *N. benthamiana* leaves. After three days, nuclei were stained with 4′,6-diamidino-2-phenylindole dihydrochloride (DAPI) (D3571, Invitrogen, USA) at 1 µg/ml. Leaf sections were examined using a LEICA SP5 confocal microscope with 10X and 63X oil-immersion objectives. Images were acquired for green fluorescence with setting at 488 nm excitation and 500–550 nm emission; DAPI at 405 nm excitation and 415–450 nm emission.

### Transcriptomic analysis

Rosette leaves from four-week-old wild-type (WT) and *AtMYB87* overexpression (OE) plants were collected in three biological replicates, and total RNA was extracted using TRIzol reagent. RNA concentration was determined with a Qubit 3.0 Fluorometer (Thermo Fisher Scientific) and the Qubit RNA HS Assay Kit, according to the manufacturer’s instructions. RNA sequencing was performed on the Illumina NovaSeq 6000 platform (Clevergene Biocorp Private Limited, Bengaluru, India). Transcriptomic data were analysed to identify differentially expressed genes (DEGs) using DESeq2 with Log2FoldChange ≥ 1 and p-value < 0.05. Upregulated and downregulated genes were identified, and overlapping genes were assessed using Venny 2.1.0 (https://bioinfogp.cnb.csic.es/tools/venny/). Gene Ontology (GO) enrichment analysis was conducted with ShinyGO 0.77 (http://bioinformatics.sdstate.edu/go/). Selected genes were validated by RT-qPCR

### RNA isolation, cDNA synthesis, and RT-qPCR

Total RNA was extracted from various *A. thaliana* tissues, using the TRIzol reagent method (15596018, Invitrogen, Canada) according to the manufacturer’s instructions. Genomic DNA was removed by DNase I treatment (EN0521, Thermo Fisher Scientific, USA). RNA concentration and quality were assessed prior to use. For first-strand cDNA synthesis, 1 μg of DNase-treated RNA was reverse-transcribed using the iScript™ cDNA Synthesis Kit (1708891, Bio-Rad, USA) following the manufacturer’s protocol. The resulting cDNA was diluted and used as a template for quantitative real-time PCR (RT-qPCR). Gene expression was quantified using gene-specific primers (**Table S7**) on a QuantStudio 6 Flex Real-Time PCR System (Thermo Fisher Scientific, USA). ACTIN2 (AT3G18780) was used as an internal reference gene for normalisation. Each reaction included at least three biological and technical replicates. Gene expression was calculated using the comparative Ct (ΔΔCt) method. Target gene expression was normalised to the mean of the reference genes, and fold-change values were calculated relative to control samples.

### Transactivation assay

For transient transactivation assays, the effector construct with 35S::GFP-AtMYB87 and the reporter construct with the target gene promoter in pKGWFS7 were each transformed into *A. tumefaciens* and were cultured at 28°C for 48 h and resuspended in infiltration medium (10 mM MES buffer, 10 mM MgCl₂, pH 5.6). The optical density was adjusted to 0.4, and cells were treated with 50 *µ*M acetosyringone (RM9145, HiMedia, India) for 4 h. Agrobacterium cultures with the effector and reporter constructs were individually co-infiltrated, and a control buffer was also used on fully expanded *N. benthamiana* leaves. After infiltration, plants were kept under standard conditions, and β-glucuronidase (GUS) activity was measured three days later. The stained tissues were then examined and photographed to check promoter activation by AtMYB87.

### Molecular docking

The AlphaFold-predicted structure of MYB87 (UniProt accession number F4JSU0) showed a short (residues 1-9) and long (residues 187-315) disordered region at the N- and C-termini, respectively. The disordered regions of MYB87 were pruned and used in protein–DNA docking studies. Molecular docking was performed using the HDOCK web server, with MYB87 as the receptor and the promoter regions of *PRX9, LAC3, UCC1, TBL31, QRT2, XTH22, RHD2, ERF1,* and *ERF5* as ligands. A15–30 bp double-stranded DNA segment for each promoter was selected to generate DNA duplex structural models using wDSSR. The trimmed MYB87 AlphaFold model and the DNA structures were then submitted to HDOCK for protein–DNA docking. The top-ranked model (Pose 1) based on the docking score was chosen for visualization and analysis using UCSF Chimera and ChimeraX (Pettersen et al. 2004, 2021). Docked MYB87_QRT2_Seq1 was used for QtPISA to characterize the interaction interface between MYB87 and QRT2_Seq1. Structural superposition of the MYB87 and WER-R2R3 (PDB id: 6KKS) was performed using the MUSTANG algorithm, and structure-based sequence alignments were visualized using ESPript 3.0 (Konagurthu, A. S., et al. 2006, Robert, X., & Gouet, P. 2014).

### Cloning, expression, and purification of MYB87 in *E. coli*

The DNA sequence encoding amino acids 18–186 of wild-type *MYB87* was amplified from *A. thaliana* cDNA using gene-specific primers (PCWL-1848 (FP) / PCWL-1849 (RP) containing *EcoRI* and *XhoI* sites (**Table S7**). The PCR product and pET-28a(+) vector were digested with *EcoRI* and *XhoI* and ligated using T4 DNA ligase to generate an N- and C-terminal 6×His-tagged MYB87 construct. The constructs were transformed into the *Escherichia coli* BL21(DE3) and C41(DE3) cells. The bacterial cultures were grown, and protein expression was induced with 0.5 mM IPTG. Cultures were incubated at 18°C for 16 h, and cells were then collected by centrifuging at 6,000 × g for 10 min at 4°C. The pellets were resuspended in lysis buffer and lysed by sonication on ice. The lysates were clarified by centrifuging at 13,000 × g for 20 min at 4°C. The supernatants were applied to QIAGEN Ni-NTA Superflow cartridges pre-equilibrated with Buffer A (50 mM sodium phosphate, pH 7.5, 400 mM NaCl). The columns were washed with Buffer A containing 20 mM imidazole, and the bound proteins were eluted using a linear gradient from 0 to 100% Buffer B (Buffer A with 400 mM imidazole). Fractions containing MYB87 as identified by 15% SDS-PAGE were pooled and dialysed overnight at 4°C against 25 mM Tris-HCl (pH 7.5) with 150 mM NaCl. The dialysed proteins were concentrated using a 10-kDa molecular-weight-cutoff Amicon Ultra centrifugal filter (Merck Millipore) and further purified by size-exclusion chromatography on a HiLoad 16/600 Superdex 75 pg column (GE Healthcare) equilibrated with the dialysis buffer (**Figure S7A**). Peak fractions were analysed by 15% SDS-PAGE (**Figure S7B**) and confirm the protein by mass spectrometry analysis (**Table S6**). The fractions containing pure protein were pooled and used for electrophoretic mobility shift assays (EMSAs).

### Mass spectrometric analysis

Coomassie-stained SDS-PAGE bands corresponding to purified MYB87 were excised from the gel and cut into small pieces of approximately 1 mm³. The gel pieces were destained using 50% acetonitrile (ACN) in 50 mM ammonium bicarbonate. The proteins were then reduced with 5 mM dithiothreitol (DTT) for 30 min, followed by alkylation with 20 mM iodoacetamide for 30 min in the dark. Subsequently, the proteins were digested with sequencing-grade trypsin at an enzyme-to-protein ratio of 1:50 (w/w) for 18 h at 37°C. The resulting peptides were extracted using 60% ACN containing 0.1% formic acid and dried under vacuum at a temperature not exceeding 40 °C. The extracted peptides were analyzed using a TripleTOF 6600 mass spectrometer (SCIEX). The acquired mass spectrometry data were analyzed using ProteinPilot software (version 5.0.2) with the Paragon algorithm. Protein identification was carried out by searching the obtained peptide data against the MYB87 protein sequence.

### Electrophoretic mobility shift assay (EMSA)

To test whether MYB87 binds directly to its target promoter, we used an electrophoretic mobility shift assay with a PCR-amplified DNA probes corresponding to candidate promoter regions (*PRX9*, *LAC3*, *RHD2*, *QRT2*, *XTH22*, *ERF5*, *UCC1*, *TBL31*) containing a putative MYB87-binding site. For each, 20 μL binding reaction was set up in 1× binding buffer (20 mM HEPES, 5% glycerol, 0.2 mM EDTA, 20 mM NaCl) with 100 nM DNA probe and different amounts of purified recombinant MYB87 protein (ranging from 0 to 0.5 μM). We used 0.5 μM of a His tagged beta xylosidase 1 (BXL1) protein as a negative control to check binding specificity. After incubating at room temperature (22–25°C) for 35 minutes, we separated the protein–DNA complexes on a 1% agarose gel in 1× TAE buffer. Electrophoresis was run at 70 V for 1 hour at 4°C. The gel was stained with 1× SYBR Gold (5 μL of 10,000× stock in 50 mL 1× TAE) in the dark with gentle shaking for 10 minutes. We visualised and recorded nucleoprotein complexes and free probe using a Bio-Rad Gel Doc imaging system (Aggarwal et al. 2010; Ream, Lewis, and Lewis 2017).

### Alcohol-insoluble residue (AIR) preparation

Fresh leaf tissues were frozen in liquid nitrogen and ground into a fine powder with a mortar and pestle. The sample was first treated with 80% (v/v) ethanol at 90°C to extract the soluble fraction. Samples were centrifuged at 18,000 × g for 15 min, and the supernatant was collected. The pellet was washed with 800 µl of 70% (v/v) ethanol, chloroform (1:1, v/v), and acetone, with centrifugation after each wash. These steps removed the remaining soluble compounds, lipids, and pigments. After the last acetone wash, pellets were dried with a HyperVAC centrifugal concentrator (NEUTEC, USA). The resulting alcohol-insoluble residue (AIR), rich in cell wall material, was collected for cell wall composition and polysaccharide analysis.

### Fourier transform infrared (FTIR) spectroscopy analysis

Alcohol-insoluble residue (AIR) from fresh leaf tissues was used for Fourier Transform Infrared (FTIR) spectroscopy to study changes in cell wall composition. AIR samples were placed on a ZnSe attenuated total reflectance (ATR) crystal and analysed with a Bruker Tensor27 FTIR spectrometer (Bruker, Germany). For each sample, 16 scans were recorded from 800 to 1800 cm⁻¹, and the resulting absorbance spectra were used to identify functional groups associated with cell wall polymers. To assign absorption bands, spectra from AIR samples were compared with those from purified cell wall polysaccharide standards, including Avicel cellulose (11365, Sigma-Aldrich, Germany), beechwood xylan (P-XYLNBE, Megazyme, Ireland), birchwood acetylated xylan (P-ACXYL, Megazyme, Ireland), xyloglucan (O-XGHDP, Megazyme, Ireland), pectin (P9135, Sigma-Aldrich, Germany), and alkali lignin (MKCP5496, Sigma-Aldrich, Germany). To compare cell wall composition among treatments, FTIR data were analysed using Partial Least Squares Discriminant Analysis (PLS-DA) in MetaboAnalyst 5.0 (https://www.metaboanalyst.ca/MetaboAnalyst/ModuleView.xhtml).

### Cellulose content analysis

Cellulose content on AIR samples was determined using the Updegraff method (Updegraff 1969). The 3 mg of AIR was incubated with Updegraff reagent (acetic acid:nitric acid:water (8:1:2, v/v/v)) at 100°C for 30 min. The samples were centrifuged at 18,000 × g for 10 min, and the supernatant was discarded. The cellulose-enriched pellet was washed with distilled water four to five times and then dried under vacuum. The dried pellet was hydrolysed with 72% (v/v) sulfuric acid to convert cellulose into soluble glucose. The glucose was then quantified using the anthrone colourimetric assay. Cellulose content was calculated from a glucose standard curve and expressed as glucose equivalents per unit AIR.

### Lignin content analysis

Lignin content in *A. thaliana* alcohol-insoluble residue (AIR) samples was quantified using the Acetyl Bromide Soluble Lignin (ABSL) method (Foster, Martin, and Pauly 2010). Briefly, 1 mg of AIR was weighed into a reaction tube and treated with freshly prepared 25% (v/v) acetyl bromide solution (135968, Sigma-Aldrich, Germany) in glacial acetic acid. The samples were incubated at 50°C for 2 h with gentle shaking to solubilise lignin from the cell wall matrix. The reaction was cooled to room temperature and neutralised with 2 M NaOH and freshly prepared hydroxylamine hydrochloride (159417, Sigma-Aldrich, India). The reaction mixture was diluted to the required volume with acetic acid, and the absorbance was measured at 280 nm using a UV–Vis spectrophotometer.

### Estimation of uronic acid

Total uronic acids were quantified using the biphenyl assay (Biswal et al. 2017). 250 μg of alcohol-insoluble residue (AIR) was resuspended in 100 μL of distilled water. To the suspension, 10 μL of sulphamate reagent and 300 μL of borate buffer solution (12.5 mM in concentrated sulfuric acid) were added. The reaction mixture was incubated at 100°C for 5 min and then cooled to room temperature. Then 5 μL of 0.15% (w/v) biphenyl reagent made in 0.5% (w/v) NaOH was added, and the samples were vortexed thoroughly for 10 min to allow colour development. After colour development, 200 μL of each reaction mixture was transferred to a 96-well microplate, and absorbance was measured at 525 nm using a microplate reader. Uronic acid and pectin contents were calculated from a standard curve prepared using citrus pectin (P9135, Sigma-Aldrich, Germany).

### Non-cellulosic monosaccharide composition analysis by high-performance ion chromatography (HPIC)

The composition of non-cellulosic cell wall monosaccharides was determined by High-Performance Anion-Exchange Chromatography coupled with Pulsed Amperometric Detection (HPAEC-PAD). Briefly, 2 mg of alcohol-insoluble residue (AIR) was hydrolysed with 1.3 M HCl at 100°C for 1 h then the samples were neutralised with an equal volume of 1.3 M NaOH and centrifuged to remove insoluble debris. The resulting supernatant was collected, diluted 25-fold with deionised water, and transferred to chromatography vials for analysis. Monosaccharide separation and quantification were performed using a Dionex ICS-6000 HPIC system (Thermo Fisher Scientific, USA) equipped with a CarboPac PA1 analytical column (4 × 250 mm) and a CarboPac PA1 guard column (4 × 50 mm). Chromatographic analysis was carried out at a flow rate of 1.1 mL min⁻¹ and a column temperature of 30°C using a gradient elution program adapted from Widmer (2011). Three eluents were used: eluent A (18 mM NaOH), eluent B (200 mM NaOH), and eluent C (100 mM NaOH containing 150 mM sodium acetate). Chromatograms were acquired and analysed using Chromeleon 7.0 software (Thermo Fisher Scientific, USA). Quantification was performed using external calibration curves generated from monosaccharide standards at concentrations of 2.5, 5, and 10 ppm. The standards included fucose, rhamnose, arabinose, galactose, glucose, mannose, and xylose.

### ROS determination

The level of apoplastic reactive oxygen species (ROS) in 10-day-old *A. thaliana* seedlings was determined by using 1 µM amplex red (Invitrogen) (Brumbarova et al., 2016), while the cytosolic ROS was measured with 5 µM CM-H₂DCFDA (Invitrogen) (Anker et al. 2009). The seedlings were left to react with the appropriate probe for 30 minutes in the dark. Imaging was carried out with a Leica SP5 confocal microscope using a 40X oil immersion objective. For amplex red, the excitation was recorded at 543 nm and emission was recorded between 580 and 600 nm. For CM-H₂DCFDA, excitation was recorded at 488 nm with emission collected between 500 and 550 nm. The fluorescence intensity was obtained from specific regions of interest under unchanged imaging conditions and background fluorescence was deducted before the analysis. The fluorescence intensity thus obtained was used as a relative indication of the amount of apoplastic or intracellular ROS accumulated.

### Lignin staining

*A. thaliana* plants were grown on half-strength MS agar plates. After 10 days, the collected roots were fixed in a pre-chilled 3:1 ethanol-glacial acetic acid mixture. The fixed roots were then gradually dehydrated and rehydrated with a graded ethanol series. The roots were first washed with 50 mM potassium phosphate buffer (pH 7.5) and then incubated in 25 µM C1 dye (a pyrimidine derivative) in the dark. After 15 min, roots were washed twice with 50 mM potassium phosphate buffer (pH 7.5) and mounted on glass slides with antifade mounting medium. The Images were taken using a Leica SP5 confocal microscope with a 40× oil-immersion objective, 488 nm excitation, and a 530–710 nm emission range (Bhalla et al., 2026).

### Infection assay

Disease-susceptibility assays were performed with *R. solanacearum* strain F1C1, as described previously (Kumar et al. 2017). Bacteria were cultured in BG broth, and the pellet was collected by centrifugation at 3,155 × g for 10 min. The pellet was sequentially washed and resuspended to a final concentration of up to 1 × 10⁸ CFU mL⁻¹ in sterile distilled water. Four-week-old *A. thaliana* plants were infected using the soil drenching method. The plants were then incubated at 28°C and 80% relative humidity in a growth chamber. Wilting symptoms were recorded daily to calculate the wilt percentage and disease progression. In planta bacterial growth was quantified by weighing infected tissues, homogenising them in sterile water, performing serial dilutions, and plating to determine bacterial density as CFU per mg of fresh tissue weight.

### Immunolocalization of cell wall glycan epitopes

Primary roots from *R. solanacearum*-infected *A. thaliana* were excised into 2–5 mm pieces and fixed in a cold 1:1 ethanol and acetic acid solution. After fixing, we dehydrated the samples in a series of ethanol solutions, each for 30 minutes. The dehydrated samples were then soaked in a 1:1 mix of LR White resin and pure ethanol for 24 h, followed by three changes into pure LR White resin, each lasting 24 h. We hardened the resin blocks by heating them at 80 °C for 2 h, then sliced them into 10 µm sections with a hand microtome. The sections were stained with C1 dye, a pyrimidine derivative, and labelled with cell wall glycan-specific antibodies (LM11, LM15, and LM20) (Avci, Pattathil, and Hahn 2012). To block nonspecific binding, we used 3% skimmed milk in 10 mM KPBS buffer (10 mM potassium phosphate buffer with 500 mM NaCl, pH 7.1) for 1 h. The sections were then incubated with primary antibodies (1:10 dilution in blocking buffer) for 1 hour. After four washes with 10 mM KPBS, the samples were incubated with anti-rat Alexa Fluor 488 secondary antibody (1:100 dilution; A11006, Invitrogen) for 1 h in the dark. Finally, we washed the sections 3-4 times with 10 mM KPBS, mounted them in Fluoromount on glass slides, and viewed them with a Leica SP5 confocal microscope using a 40×oil-immersion lens and 488 nm excitation.

### Isolation of soluble sugars

Soluble sugars from *R. solanacearum*-infected *A. thaliana* infected leaves were extracted from homogenised tissues using a modified ethanol extraction method (Landhäusser et al. 2018). Briefly, 200 mg of tissue powder was mixed with 1 mL of 80% (v/v) ethanol and incubated at 90°C for 5 min to extract soluble carbohydrates and other small metabolites. Samples were centrifuged to separate insoluble material, and the supernatant was collected. The ethanol extract was dried with a HyperVAC centrifugal concentrator (NEUTEC, USA) and then resuspended in 300 μL of distilled water. Then, total sugar was quantified by the phenol-sulphuric acid method.

### Estimation of total sugar content

Total soluble sugar content was measured using a microplate-based phenol–sulfuric acid assay (Avci et al. 2012). Briefly, 50 μL of the sugar extract was mixed with 50 μL of 5% (v/v) phenol solution (Q26355, Thermo Fisher Scientific, USA) in a glass test tube. Then, 250 μL of concentrated sulfuric acid was added slowly. The reaction was left at room temperature for 20 min to develop colour. Next, 250 μL of the mixture was transferred to a costar 3598 96-well ELISA plate, and absorbance was measured at 490 nm using a microplate reader. Total sugar concentration was calculated from a D-glucose standard curve (5–50 μg mL⁻¹) and expressed as glucose equivalents. The sugar concentration was diluted up to the to 200 μg/ml and MYB87 promoter activation was performed in *A. thaliana* and *N. benthamiana* as explained above.

### Statistical analysis and data representation

The experiments on the MYB87-OE and *myb87* lines were performed with 3-5 biological replicates. Each biological replicate comprises 10 to 15 plants. The data analysis was performed in MS Excel using Student’s *t*-test, Data were analysed in MS Excel using Student’s t-test, and ANOVA was conducted in JASP tool. Results are presented in GraphPad Prism with standard deviations.

### Accession numbers

Sequence data from this article can be found in the GenBank/ EMBL/TAIR data libraries under accession numbers, MYB87 (AT4G37780), PRX9 (AT1G44970), AT2G30210 (LAC3), AT2G32300 (UCC1), AT3G07970 (QRT2), AT1G73140 (TBL31), AT5G57560 (XTH22), AT5G51060 (RHD2), AT4G17500 (ERF1), AT5G47230 (ERF5) and accession numbers of other genes can be found in primer list (**Table S7**). The RNA-sequencing data have been deposited in the [Indian Nucleotide Data Archive](https://ibdc.dbt.gov.in/inda/) (INDA), which syncs directly with the International Nucleotide Sequence Database Collaboration (INSDC), at the Indian Biological Data Centre (IBDC), with INDA accession ID INRP000750 and INSDC accession ID PRJEB128297.

## Results

### Xylobiose specifically induces *MYB87* expression and oligosaccharide treatment transactivates promoter of MYB87

To identify transcription factors involved in xylobiose (XB)-mediated signalling, we analysed the transcriptome of *A. thaliana* rosette leaves after 30 min of XB treatment from our previous study (Dewangan et al., 2023). Functional annotation of the top 10 upregulated genes after 30 min of XB treatment compared to the mock, identified by RNA-seq, suggested candidate genes associated with cell-wall regulation, defence and stress responses, and hormone signalling-related processes in *A. thaliana* **(Figure 1)**. The upregulation of WRKY22/AT4G01250 suggests the involvement of defence-associated transcriptional regulation and MAPK-mediated immune signalling (Adachi et al. 2015; Hsu et al. 2013), while CHAT/AT3G03480 may reflect a wound-related response involving green-leaf volatile production (D’Auria et al. 2007). AHP4/AT3G16360 may contribute to hormone-associated regulation of growth and development through cytokinin-related phosphorelay signalling (Hutchison et al. 2006). Among all these genes, MYB87/AT4G37780 was one of the most highly upregulated, which may have a potential role in regulating cell-wall organisation and remodelling (Fujiwara et al. 2014). Therefore, we selected MYB87 for our further study. *MYB87* expression was further validated by reverse transcriptase quantitative polymerase chain reaction (RT-qPCR)-at different time points following XB treatment. *MYB87* expression was significantly higher at different time point as compared to mock **(Figure 1B)**. To determine whether this response was specific to *MYB87*, the expression profiles of closely related R2R3-MYB family (members were examined using the RNA-seq dataset **(Figure S1A)**. Unlike *MYB87*, homologous genes, including *MYB36*, *MYB37*, *MYB38*, *MYB68*, and *MYB84,* were not differentially expressed after xylobiose treatment as compared to mock (**Figure S1B)**. The selective induction of *MYB87* indicates that XB does not broadly activate members of this MYB subfamily but instead elicits a highly specific transcriptional response.

**Figure 1.**
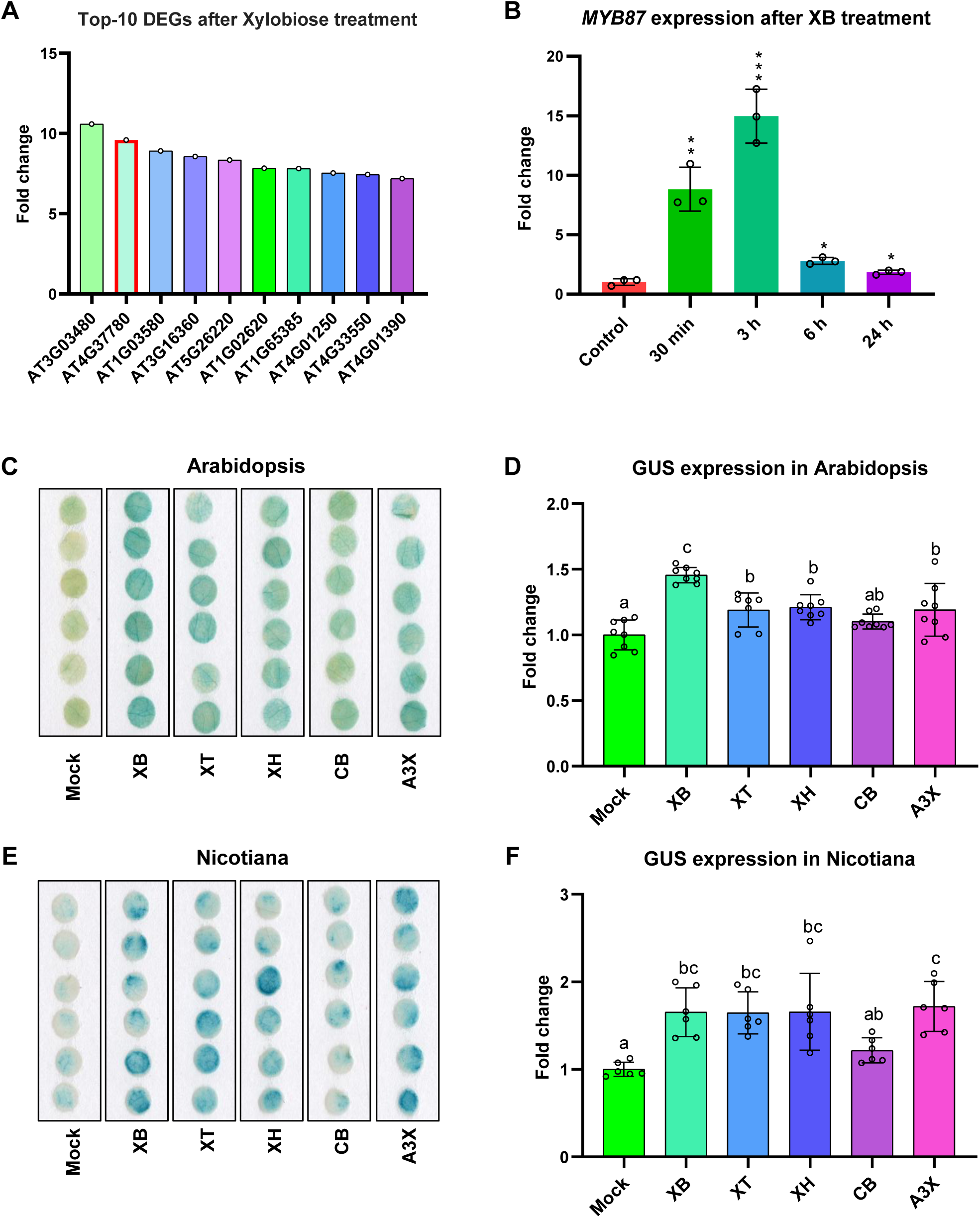
XB induces MYB87 transcription and activates the MYB87 promoter. **(A)** The top ten upregulated genes identified by RNA-seq in *A. thaliana* rosette leaves after treatment with 100 µM xylobiose (XB) for 30 minutes. **(B)** Quantitative RT-PCR analysis of *MYB87* expression following 100 µM XB treatment at multiple time points. **(C, D)** Histochemical and quantitative evaluation of p*MYB87::GUS* activity in transiently transformed Arabidopsis leaves treated with XB, xylotetraose (XT), xylohexaose (XH), cellobiose (CB), and arabinoxyl-xylobiose (A3X). **(E, F)** Histochemical and quantitative evaluation of p*MYB87::GUS* activity in transiently transformed Nicotiana leaves after treatment with the above-mentioned elicitors, and GUS accumulation was quantified from independent biological replicates. Data represent the mean ± SD, *n* = 3 biological replicates for expression analysis, with Student’s t-test at ***p ≤ 0.001, **p ≤ 0.01, *p ≤ 0.05. Data represent the mean ± SD, *n* = 6-8 biological replicates for GUS analysis, and the different letters indicate statistical significance, which was determined by one-way ANOVA followed by Tukey’s post hoc test (α = 0.05). **Alt text:** Figure 1. RNA-seq and qRT-PCR analyses show XB-induced *MYB87* expression. GUS staining and quantification demonstrate activation of the *MYB87* promoter by XB, XT, XH, CB and A3X in transiently transformed *Arabidopsis* and *Nicotiana* leaves.

To investigate whether *MYB87* transcription is regulated by additional immune elicitors, the promoter was amplified and cloned into the pKGWFS7 GUS vector. The activity was monitored in transiently transformed wild-type (WT) *A. thaliana* rosette leaf plants with a pMYB87::GUS reporter following treatment with structurally distinct oligosaccharides xylotetraose (XT), xylohexaose (XH), cellobiose (CB) and, arabinoxylotriose (A3X). All elicitors treatment significantly increased MYB87 promoter activity relative to the control; however, XB consistently produced the strongest induction as compared to other elicitor treatments **(Figures 1C and 1D)**. To determine whether this transcriptional regulation is conserved across species, promoter activity was further assessed in *N. benthamiana* leaves by a transient transactivation assay. In consistent with *A. thaliana* transactivation data, all elicitors significantly increased promoter activity. XB, XT and XH elicited comparable induction levels; A3X produced the strongest activation, whereas CB induced a weaker but significant response **(Figure 1E and 1F)**. To further validate the promoter activation results, *Arabidopsis* leaves were treated with the indicated oligosaccharides and *MYB87* expression was quantified. Consistent with the promoter-reporter assays, XOS treatments significantly induced *MYB87* transcript accumulation (Figure S1C). Collectively, these findings indicate that *MYB87* is transcriptionally activated by diverse DAMP-associated oligosaccharides in both homologous and heterologous systems. Among the elicitors tested, xylo-oligosaccharides elicited a stronger transcriptional response than cellobiose in *A. thaliana*

To characterise the spatial expression pattern of *MYB87*, the tissue-specific expression pattern was monitored using two stable lines of MYB87 promoter fused with *GLUCURONIDASE (GUS)* transgenic lines (pMYB87::GUSL1 and pMYB87::GUSL2). Histochemical GUS staining revealed strong MYB87 promoter activity in leaf veins, throughout the root vasculature, particularly in xylem tissues, and prominent expression around the developing lateral root primordia. The promoter of MYB87 was weakly expressed in leaf veins of 10-days-old seedling and 4-week-old rosette leaf (**Figure S2A-S2C**). The GUS expression was higher in roots and more specifically at root primordia initiation and progressively decreased in matured root primordia (**Figure S2D-S2E**). In the stem and at root tips, promoter activity was low or not detected **(Figure S2F-S2G)**. Collectively, the GUS reporter analysis revealed that *MYB87* is preferentially expressed in root and vascular tissues.

### MYB87 regulates root system architecture

To investigate the role of MYB87, it was cloned into the GFP tagged vector. The subcellular localisation was assessed by transiently infiltrating the 35S::GFP-MYB87 construct in *N. benthamiana* leaves and imaging using confocal microscopy. The nucleus-specific marker 4′,6-diamidino-2-phenylindole (DAPI) was used for colocalization. MYB87-GFP was co-localized with DAPI with high the pearson correlation coefficient indicating that MYB87 was localised into the nucleus **(Figure 2A)**. To perform functional characterization, loss-of-function (*myb87-5* and *myb87-16*) lines were generated using the CRISPR-Cas9, the *myb87-5* and *myb87-16* lines showed 58 bp indel and 56 bp deletion in exon 3 respectively (**Figure S3A and S3B**). We also generated gain-of-function lines expressing MYB87 under the control of 35S promoter i.e., MYB87-OE2 and MYB87-OE3. RT-qPCR confirmed the reduced expression of MYB87 in CRISPR lines and increased gene expression in overexpressing lines in both leaves and roots. In leaves, the abundance of *MYB87* transcript increased in *MYB87-OE2* and *MYB87-OE3*, respectively, whereas expression was reduced in *myb87-5* and *myb87-16* as compared to WT plants **(Figure 2B)**. Similarly, in root, *MY87* transcript levels increased approximately 5-fold in the overexpression lines and decreased in the *myb87* mutant lines. These data confirmed the successful generation of *MYB87* gain- and loss-of-function lines **(Figure 2C)**.

**Figure 2.**
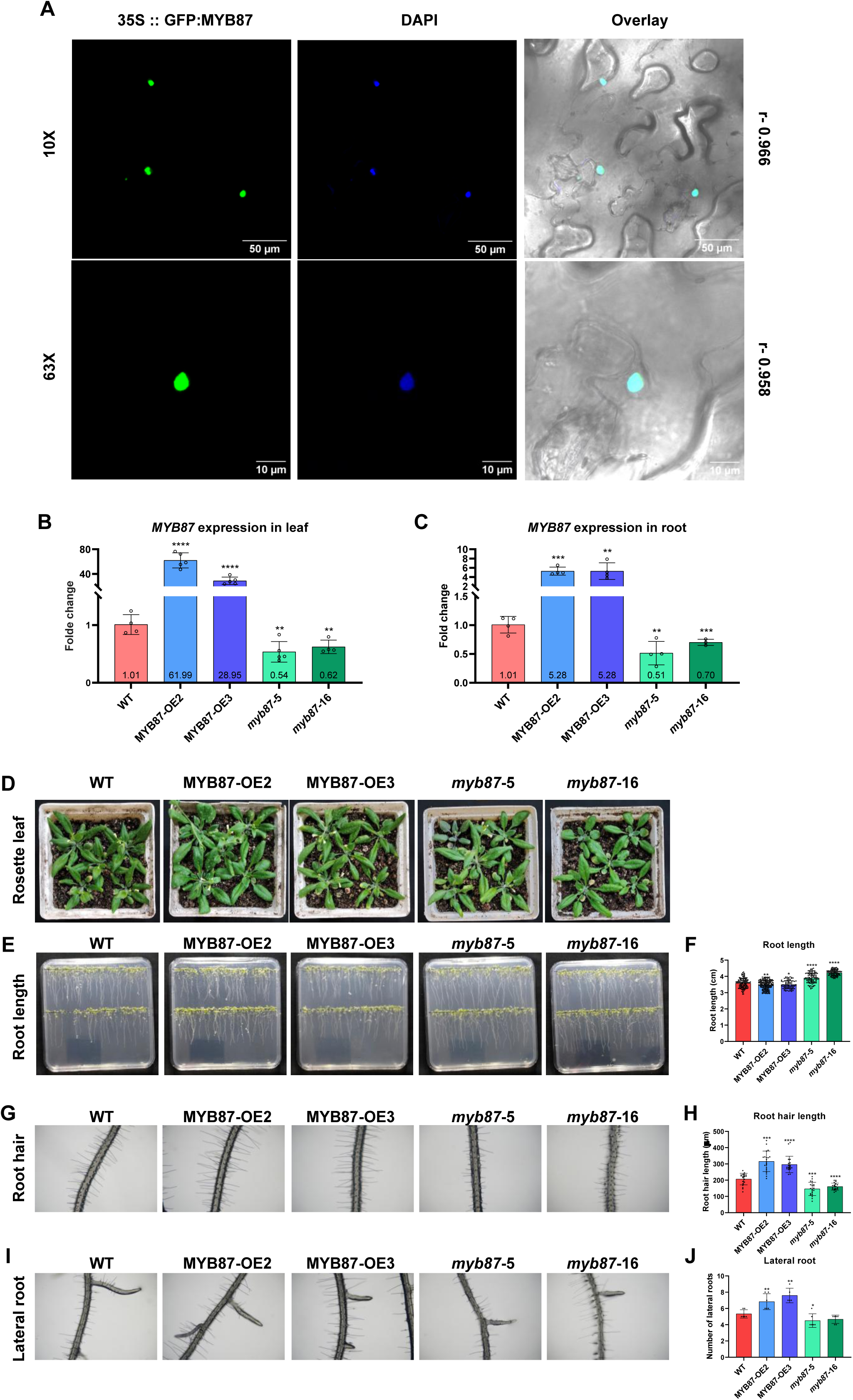
MYB87 is a nuclear-localised transcription factor that regulates root development. **(A)** Subcellular localisation of MYB87 in transiently transformed Nicotiana leaves, visualised by confocal microscopy at 10× and 63× magnification. **(B, C)** *MYB87* transcript abundance in leaves and roots of wild-type (WT), *MYB87-OE2*, *MYB87-OE3*, *myb87-5*, and *myb87-16* plants, as determined by qRT-PCR. **(D)** Representative shoot phenotypes of 4-week-old plants for each genotype. **(E, F)** Representative primary root phenotypes and primary root length of 10-day-old seedlings. **(G, H)** Representative root hair phenotypes and root hair length of 10-day-old seedlings. **(I, J)** Representative lateral root phenotypes and lateral root number per seedling of 10-day-old seedlings. Data represent the mean ± SD; n = 4, n = 85, n = 20, and n = 6 biological replicates for expression analysis, root length, root hair length, and lateral root, respectively. Student’s t-test at ****p ≤ 0.0001, ***p ≤ 0.001, **p ≤ 0.01, *p ≤ 0.05. **Alt text:** Figure 2. Confocal microscopy shows nuclear localisation of MYB87. Gene expression and phenotypic analyses compare wild-type, overexpression and mutant plants, revealing differences in shoot morphology, primary root length, root hair length and lateral root development.

To determine whether *MYB87* regulates plant development, rosette leaf and root phenotypes were analysed in 4-week-old plants and 10-day-old seedlings. No obvious differences in rosette leaf development were observed among the genotypes **(Figure 2D)**. However, root architecture was strongly influenced by *MYB87* expression. Primary root length was significantly reduced in the MYB87 overexpression lines **(Figure 2E and 2F).** In contrast, the *myb87* mutant lines exhibited significantly longer primary roots, demonstrating that *MYB87* negatively regulates primary root elongation. However, root hair length showed the opposite trend, where in *MYB87-OE lines* exhibited significantly increased root hair length and *myb87* mutants had shorter root hairs than WT **(Figure 2G and 2H)**. This indicated that *MYB87* positively regulates root hair elongation. A similar pattern was observed for lateral root development. Also, *MYB87-OE* lines produced significantly more lateral roots, however numbers were significantly reduced in the *myb87* mutant lines **(Figure 2I and 2J)**. Collectively, these findings demonstrate that *MYB87* positively regulates lateral root and root hair elongation while negatively regulating primary root growth. These effects of *MYB87* on developmental processes represent an important contribution to the modulation of root system architecture.

### MYB87 overexpression activates transcriptional programs associated with cell wall remodelling and defence responses

To further investigate the molecular function of MYB87 in regulating in different plant cell wall processes, we performed RNA sequencing of MYB87-OE plants. Comparative transcriptomic analysis between MYB87-OE and wild-type plants identified 753 differentially expressed genes (DEGs), comprising 600 upregulated and 153 downregulated genes **(Table S1, Figure 3A)**. Gene Ontology (GO) enrichment analysis of the biological processes of upregulated DEGs revealed significant enrichment of genes involved in cell wall organisation or biogenesis and response to stress **(Figure 3B)**. Among them, 49 genes were associated with cell wall organisation or biogenesis, whereas 145 genes were categorised as stress-responsive **(Table S2 and S3)**. GO analysis of cellular components and molecular function further confirms that the DEGs mainly act on the cell wall components and are involved in its modification and biosynthesis **(Figure 3C and 3D)**, suggesting that MYB87 regulates transcriptional networks associated with both cell wall remodelling and defence responses.

**Figure 3.**
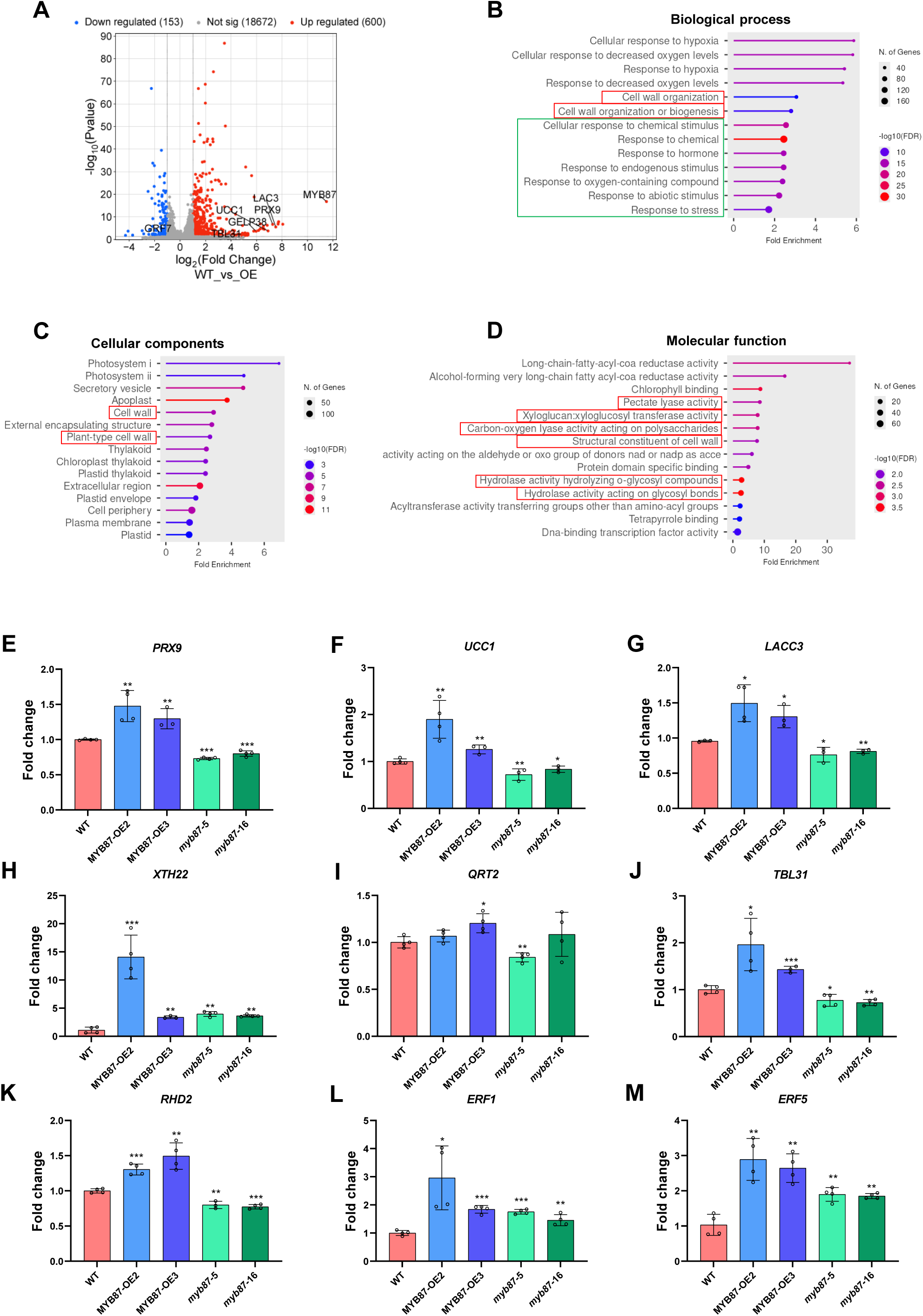
MYB87 overexpression activates cell wall- and defence-associated transcriptional networks. **(A)** Representative volcano plot of differentially expressed genes (DEGs) from RNA-seq analysis of leaves from *MYB87-OE* plants compared with wild-type (WT) plants. **(B)** Gene Ontology (GO) enrichment analysis of biological processes associated with upregulated DEGs. **(C, D)** GO enrichment analysis of cellular component and molecular function categories associated with DEGs. **(E–M)** RT-qPCR validation of selected MYB87-responsive genes in roots of 10-day-old WT, *MYB87-OE2*, *MYB87-OE3*, *myb87-5*, and *myb87-16* seedlings using *ACTIN* as a reference gene. Data represent the mean ± SD, *n* = 3-4 biological replicates. Student’s t-test at ***p ≤ 0.001, **p ≤ 0.01, *p ≤ 0.05. **Alt text:** Figure 3. RNA-seq analysis reveals differentially expressed genes and enriched biological processes, cellular components and molecular functions in *MYB87*-overexpressing plants. qRT-PCR confirms altered expression of selected cell wall- and defence-associated genes across wild-type, overexpression and mutant seedlings.

For further studies, we selected the top 30 differentially regulated genes that are involved in cell wall remodelling and immunity; and validated their expression by RT-qPCR using leaf and root samples. The expression of selected genes related to lignin polymerisation; *PEROXIDASE 9 (PRX9)*, *UCLACYANIN 1 (UCC1)*, and *LACCASE 3 (LAC3)* (Datta et al. 2026; Reyt et al. 2020; Rojas-murcia et al. 2020; Zhuang et al. 2020), matrix polysaccharides remodeling; *XYLOGLUCAN ENDOTRANSGLUCOSYLASE/HYDROLASE 22 (XTH22), QUARTET2 (QRT2)*, and *TRICHOME BIREFRINGENCE-LIKE 31 (TBL31)* (Ogawa et al. 2009; Yuan et al. 2016; Zhang et al. 2022), and defence related genes; *ROOT HAIR DEFECTIVE 2 (RHD2)*, *ETHYLENE-RESPONSIVE TRANSCRIPTION FACTORS (ERF1),* and *ERF5* (Dubois et al. 2015; Fujimoto et al. 2000; Kub and Ticha 2022) was significantly reduced in the *myb87-5* and *myb87-16* leaf samples (**Figure S4A-S4I)**. This gene expression data was further confirmed in 10-day-old root samples. We found that the PRX9, *UCC1, LAC3, QRT2, TBL31, RHD2* were upregulated in MYB87-OE lines whereas most of them were downregulated in the *myb87-5* and *myb87-16* lines. The expression of *XTH22, ERF1*, and *ERF* gene expression were significantly higher in MYB87 lines compared to WT **(Figure 3E-3M)**. Collectively, the RNA sequencing and RT-qPCR analyses indicated that MYB87 may alter plant cell wall and stress-responsive processes.

### MYB87 directly binds and activates promoters of genes associated with cell wall remodelling and defence responses

To identify downstream genes directly regulated by MYB87, transient GUS transactivation assays were performed by co-expressing 35S::MYB87 effector construct with pTarget::GUS reporter constructs of candidate target genes in *N. benthamiana*. Candidate genes identified from the MYB87 overexpression lines were selected based on the magnitude and significance of differential expression, as well as their established or predicted roles in cell wall remodelling and potential involvement in plant immunity and defence responses. From the broader set of MYB87-responsive genes, we selected *LAC3*, *PRX9*, and *UCC1,* which are associated with lignin polymerisation; *TBL31*, *QRT2*, and *XTH22* are involved in polysaccharide remodelling, or cell wall-related processes; *ERF1* and *ERF5* are associated with transcriptional regulation of plant immune and defence responses; and *RHD2* is involved in ROS generation and root hair development. Thus, these genes were selected to represent distinct functional categories and to test whether MYB87 directly coordinates transcriptional regulation of cell wall-associated and defence-related processes. To understand whether MYB87 can activate expression of selected genes, we cloned the promoter of above genes in GUS vector and performed the transactivation assay in *N. benthamiana* leaves. The leaf was divided into quadrants containing mock, effector construct, reporter construct and reporter plus effector (**Figure S5A and S5B**). Expression of MYB87 (effector) alone did not significantly alter GUS accumulation. Likewise, promoter-target::GUS constructs (reporter), when expressed individually, exhibited only basal or moderate GUS activity. In contrast, co-expression of 35S::MYB87 (effector) with the candidate gene promoters (reporter) significantly increased GUS accumulation, indicating that MYB87 functions as a transcriptional activator. Among the promoters examined, *LACC3*, *PRX9*, *UCC1*, and *TBL31, QRT2* showed the strongest MYB87-mediated transactivation. MYB87 also significantly activated the promoters of *XTH22*, *ERF1*, *ERF5*, and *RHD2* **(Figure 4A-4I)**. These experiments suggested that MYB87 can directly regulate a broad transcriptional network of genes linking cell wall remodelling and immunity.

**Figure 4.**
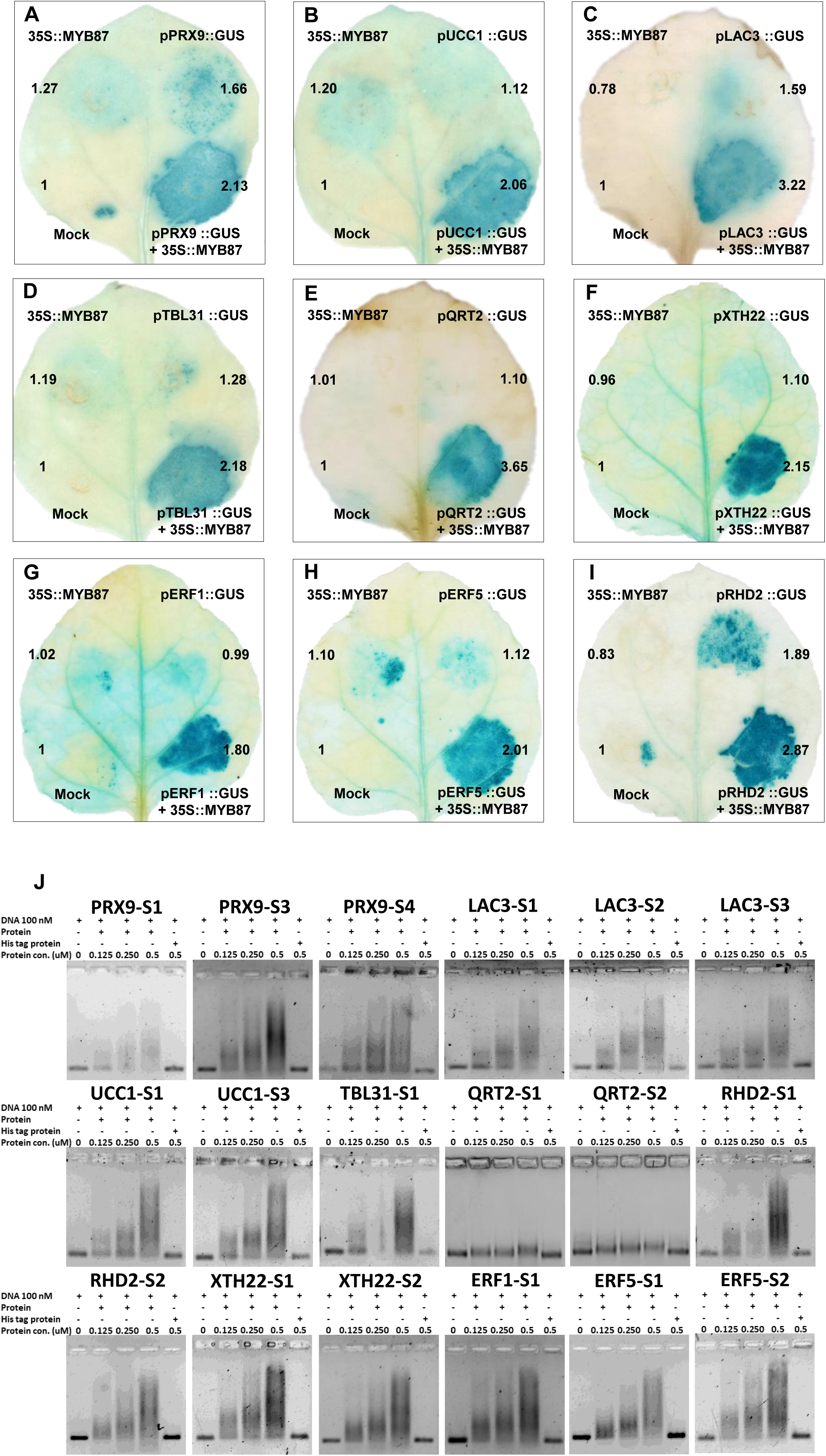
MYB87 activates and binds to the promoters of cell wall- and defence-associated genes. (A–I) Transient promoter transactivation assays were conducted in *N. benthamiana leaves*. GUS activity was quantified from independent biological replicates and normalised to mock treatment. The representative leaf with values shown in the figure, with n = 3. (J) Electrophoretic mobility shift assays (EMSA) showing binding of MYB87 protein to candidate gene promoter fragments. **Alt text:** Figure 4. Transient promoter assays demonstrate MYB87-mediated activation of candidate cell wall- and defence-associated gene promoters. Electrophoretic mobility shift assays show the binding of MYB87 protein to selected promoter DNA fragments.

To understand the binding sites of MYB87 to the respective promoter region, the AlphaFold structure of MYB87 lacking the disordered region was docked on double-stranded DNA fragments of different promoters using the HDOCK server (Yan et al. 2017, 2020). The best-predicted model, chosen based on docking score, was analysed to understand how MYB87 recognises its target DNA sequences. Many promoter fragments showed stable interactions, with docking scores ranging from −208.07 to −264.87 and confidence scores ranging from 0.76 to 0.91. Among them, the QRT2_Seq1 promoter (QRT2_Seq1) exhibited the most favourable interaction (**Table S4**). The structure of MYB87 consists of two MYB repeats (R1: residues 9-66 and R2: residues 67-117). R2 and R3 are connected by a 10-residue linker (63RPNLKHGGFT72). The interface is constituted by multiple residues R55, K52, K106, Y61, K115, N107 and S91 from MYB87 and A14, G45, T44, C16 and C12 from DNA directly involving fifteen hydrogen bonds (**Figure S6A**). The surface representation of the MYB87–QRT2_Seq1 model indicated that the R2R3 MYB DNA-binding domain residues in the DNA major groove. The contacts involved both nucleotide bases and sugar–phosphate backbone interactions in MYB87–QRT2_Seq1 recognition, and the recognition surface contains highly positively charged residues at H3 and H6, specifically creating a positively enriched binding site for DNA recognition (**Figure S6B**). MYB87 was composed with nine-helices, H1 (T19-H32), H2 (L41-I45), H3 (G51-L62), H4 (E74-I86), H5 (W90-Q96) and H6 (D102-L118), H7 (G122-R135), H8 (T155-V165), H9 (P168-N183) (**Figure S6C**). The MYB87–QRT2_Seq1 complex model was compared with the crystal structure of *A. thaliana* WER R2R3-MYB–DNA complex (PDB ID: 6KKS) (Wang et al. 2020). WER also belongs to the R2R3-MYB transcription factors family and shares 37% sequence identity with MYB87. The DNA-binding domain of MYB87 and the WER R2R3-MYB domain showed a similar structural fold with an RMSD of 1.026 Å, and the highly conserved residues were present in the H3 and H6 helices of MYB87, and the first MYB repeat resembles that of R2R3-MYB more closely than the second one (**Figure S6C, S6D**). This positioning is consistent with the canonical DNA-binding mode of R2R3-MYB proteins, namely that the third helices of the R2 and R3 repeats face the major groove to enable DNA recognition (Ogata and Morikawa 1994). At the residue level, several residues contributing to the predicted MYB87-QRT2_Seq1 interface are either conserved or replaced by conservative substitutions compared with the corresponding residues in WER (**Figure S6D**).

From the predicted DNA-binding model of MYB87, and by comparing its structure with that of a validated R2R3-MYB–DNA complex as well as taking into account the previously reported DNA-binding sequence preferences of MYB (TAACAA, AACCT, and TAACCG), it was found that these sequences are likely to be binding sites for MYB87 within the selected promoter regions. Previous studies have shown that R2R3-MYB proteins bind to sequences containing AACC and their similar variants. The TAACAA sequence has been identified as a MYB-binding element in the gibberellin-responsive promoter of the barley α-amylase gene (Gubler et al. 1995), while sequences containing AACCT have been described as MYB-recognition elements in *A. thaliana* (Lou et al. 2017). Furthermore, TAACCG includes the AACnG consensus sequence, which is associated with MYB DNA recognition and has been experimentally determined for the *A. thaliana* R2R3-MYB protein AtMYB44 (Jung et al. 2012). Moreover, structural studies showed that the third helices of the R2 and R3 MYB repeats act as recognition helices by inserting into the major groove of the DNA and thereby enabling sequence-specific recognition of the AACnG motif (Ogata and Morikawa 1994). Hence, the occurrence of these sequences in selected promoter fragments together with the predicted interactions between MYB87 and DNA, led to the identification of TAACAA, AACCT and TAACCG as candidate MYB87-binding sites. Based on these predicted binding sites and the structural analysis, promoter regions containing the candidate sequences were chosen for experimental verification. Specific DNA fragments were amplified from the pENTR-cloned promoters using site-specific promoter primers as shown in gel images **(Table S5, Figure S7A).** The promoter fragments obtained from 106 to 501 bp and included the predicted MYB87-binding sequences. The wild-type *MYB87* was cloned into pET-28a (+) and was expressed into the *Escherichia coli* BL21(DE3) and C41(DE3) cells. The MYB87 protein was purified via affinity and size-exclusion chromatography (**Figure S7B**). The fractions containing MYB87 were further confirm by SDS-PAGE and mass spectrometry analysis (**Figure S7C, Table S6**). These fragments and purified protein were then used for electrophoretic mobility shift assays (EMSAs) to investigate the MYB87–DNA interactions.

In the presence of recombinant MYB87, the promoter DNA probes exhibited a mobility shift. As the MYB87 concentration increased from 0 to 0.5 μM, DNA migration progressively slowed, producing a diffuse, slower-migrating signal compared with the free DNA probe. In contrast, in the absence of MYB87, the DNA probe migrated mainly as the free probe. It thus follows that the recombinant MYB87 binds to the promoter fragments that contain the predicted MYB87-binding sequences, offering experimental evidence for direct MYB87–DNA binding. For *PRX9*, *LAC3*, and *ERF5*, three promoter fragments containing putative MYB87-binding sites were selected. Two such fragments were amplified for each of *UCC1*, *QRT2*, *RHD2*, and *XTH22*, whereas a single fragment was amplified for TBL31. All amplified promoter fragments migrated more slowly after incubation with MYB87 protein, confirming that MYB87 binds directly to the promoter regions of these target genes. Overall, the combination of the predicted MYB87-DNA docking interactions, the structural superposition with the WER R2R3-MYB–DNA complex, and the previously characterised preferences of MYB for DNA-binding sequences resulted in the identification of TAACAA, AACCT and TAACCG as candidate MYB87-binding sites. Additionally, all these data demonstrated multiple direct targets of MYB87 which are involved in cell wall and immunity related biological processes.

### MYB87 modulates cell wall composition and matrix polysaccharide organisation

In our study, transcriptomic analysis identified several cell wall-related genes regulated by MYB87. Additionally, the direct targets of MYB87 can regulate plant cell wall composition. Therefore, we checked the cell wall composition MYB87 overexpressing and *myb87* lines by fourier-transform infrared (FTIR) and biochemical analyses in alcohol insoluble residue fraction (AIR), FTIR analysis, followed by principal component analysis with partial least squares discriminant analysis (PLS-DA), revealed distinct clustering of the genotypes based on their FTIR spectral profiles (Das et al. 2024). In the 2D PLS-DA score plot, the MYB87 overexpression and *myb87* mutant lines had separate clustering of the multivariate space, with WT plants positioned separately from the respective MYB87 genotypes, indicating genotype-dependent differences in cell wall-associated functional groups **(Figure 5A and 5B)**. The clustering of these genotypes was further supported by the positive Q² value from the PLS-DA model, indicating that the spectral differences were associated with changes in cell wall composition **(Figure 5C)**. Together, these results suggested that MYB87 activity can influence the biochemical composition of the plant cell wall. To further determine which components are affected by MYB87 expression modulation, the lignin content was quantified. As compared with the WT, both *MYB87-OE2* and *MYB87-OE3* showed increased lignin content, whereas *myb87-5* and *myb87-16* had lower lignin content **(Figure 5D)**. We further quantified total sugar content and WT, both *MYB87-OE2* and *MYB87-OE3* overexpression lines have reduced total sugar content. In contrast, loss-of-function mutants have more total sugars than WT **(Figure 5E)**. Further, compared with the WT, both *MYB87-OE2* and *MYB87-OE3* overexpression lines showed reduced cellulose content; in contrast, the *myb87-5* and *myb87-16* exhibited increased cellulose content **(Figure 5F)**. To further evaluate changes in matrix polysaccharides with MYB87 expression, using HPAEC-PAD and biphenyl method. The *MYB87-OE* lines have reduced uronic acid and cellulosic glucose content; in contrast, mutant lines showed opposite trend for both sugars (**Figure 5G**, **Figure 5H)**. Galactose levels were reduced in both the overexpression and loss-of-function lines. Fucose and rhamnose showed opposite responses depending on MYB87 expression, with reduced levels in the overexpression lines and increased levels in the *myb87* mutants. In contrast, arabinose content was slightly increased in the MYB87 overexpression lines but decreased in the *myb87* mutants **(Figure 5H)**.

**Figure 5.**
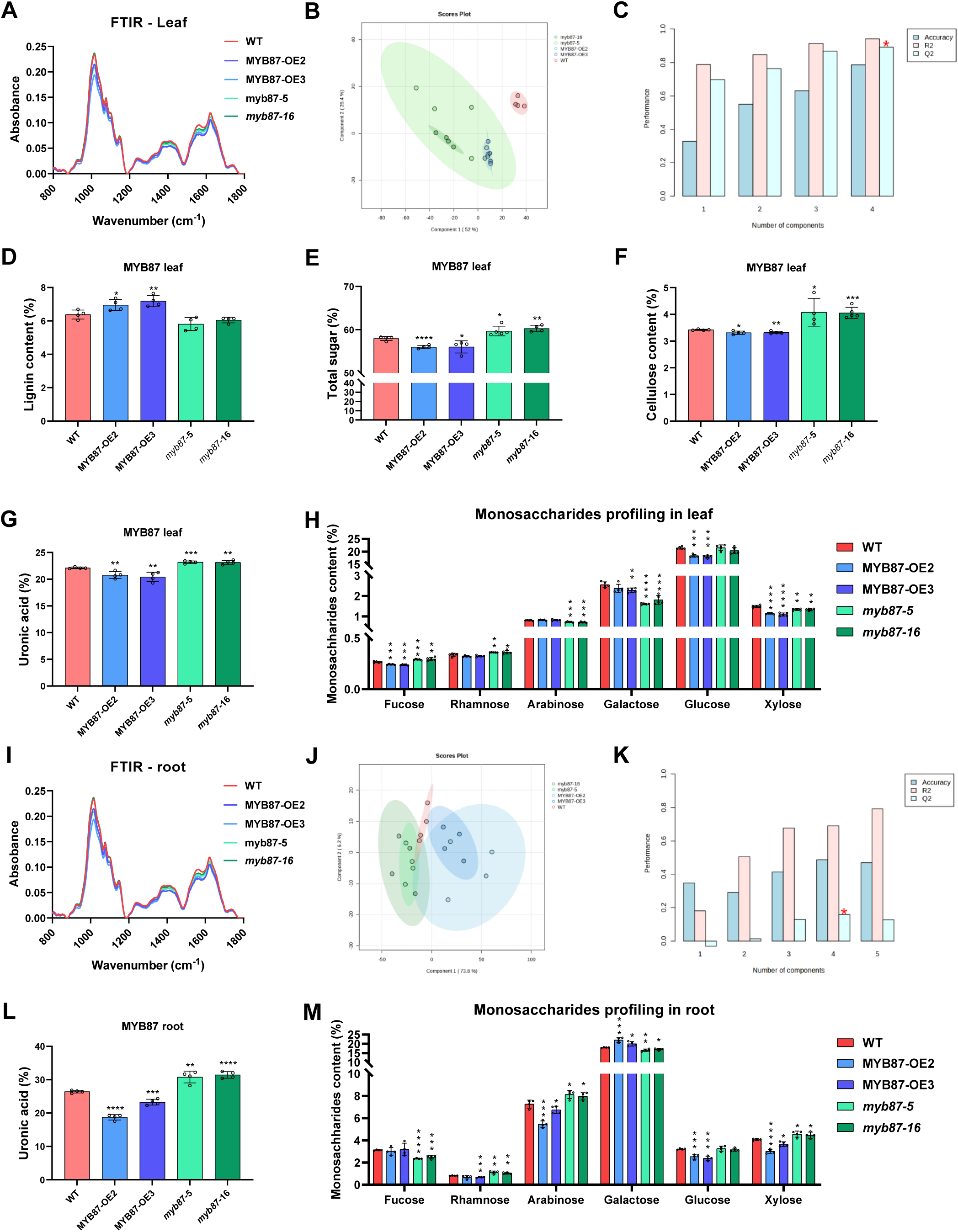
MYB87 alters cell wall composition in leaves and roots. FTIR and biochemical analyses were performed on alcohol-insoluble residues (AIR) from leaves of wild-type (WT), *MYB87-OE2*, *MYB87-OE3*, *myb87-5*, and *myb87-16* plants. **(A)** FTIR spectral profiles of leaves, **(B)** PLS-DA score plot illustrating genotype-dependent separation, and **(C)** Model performance based on the Q² value, **(D)** Total soluble sugar content, **(E)** acetyl bromide-soluble lignin content, **(F)** cellulose content, and **(G)** Total uronic acid content in the indicated genotypes. **(H)** Monosaccharide composition of leaf matrix polysaccharides determined by HPAEC-PAD following HCl hydrolysis of AIR. FTIR and biochemical analyses were also performed on AIR from roots. **(I)** FTIR spectral profiles, **(J)** PLS-DA score plot, and **(K)** Model performance based on Q². **(L)** Total uronic acid content in roots of the indicated genotypes. **(M)** Monosaccharide composition of root matrix polysaccharides determined by HPAEC-PAD following HCl hydrolysis. Data represent the mean ± SD, *n* = 4-5 biological replicates. Student’s t-test at ****p ≤ 0.0001, ***p ≤ 0.001, **p ≤ 0.01, *p ≤ 0.05. **Alt text:** Figure 5. FTIR spectra and PLS-DA plots reveal genotype-dependent differences in leaf and root cell wall composition. Biochemical analyses show variations in soluble sugars, lignin, cellulose, uronic acids and matrix polysaccharide monosaccharide composition among wild-type, overexpression and mutant plants.

We further analysed changes in cell wall composition in roots, FTIR analysis revealed that wild-type (WT), MYB87 overexpression (*MYB87-OE2* and *MYB87-OE3*), and loss-of-function (*myb87-5* and *myb87-16*) plant showed different clustering by PLSDA plot with significant Q² value with WT plants positioned separately from the respective altered-MYB87 genotypes, indicating genotype-dependent differences in cell wall-associated functional groups **(Figure 5I and J, 5K)**. Compared with the WT, both *MYB87-OE2* and *MYB87-OE3* overexpression lines exhibited reduced uronic acid content, and the *myb87-5* and *myb87-16* accumulated higher levels of uronic acid **(Figure 5L)**. Further, alteration of MYB87 expression resulted in distinct changes in several matrix polysaccharide components (**Figure 5M**). Both MYB87 overexpression lines exhibited reduced levels of rhamnose, arabinose, and galactose, accompanied by increased glucose and reduced xylose levels relative to the WT. In contrast, the *myb87-5* and *myb87-16* mutants showed increased levels of rhamnose, arabinose, and glucose, whereas galactose and fucose were reduced. Overall, this data indicated that MYB87 overexpression increases the lignin content and decreases overall polysaccharide content in both root and leaf tissue.

### MYB87 enhances immune responses and confers resistance to bacterial pathogens

In addition to genotype-specific changes in cell wall composition, the RNA-seq analysis also showed upregulation of *ROOT HAIR DEFECTIVE 2* (*RHD2/AtRBOHC*) and *RARE COLD-INDUCIBLE GENE 3* (*RCI3*) in the MYB87 overexpressing lines, *RHD2* encodes a plasma membrane-localised NADPH oxidase that generates superoxide (O₂⁻), which can be converted to hydrogen peroxide (H₂O₂) and is required for root hair development and cell expansion (Foreman et al. 2003). Promoter-reporter transactivation assays, molecular docking and EMSA revealed that the *RHD2* is direct transcriptional target of MYB87. *RCI3* encodes a class III peroxidase involved in ROS metabolism and stress responses in *Arabidopsis* (Kim et al. 2010). The upregulation of these genes suggests that MYB87 is coordinating cell wall remodelling and ROS associated pathways. To further investigate the role of MYB87 in ROS accumulation H₂O₂ levels were measured in the MYB87 lines.

Compared with the wild type, the MYB87-OE2 and MYB87-OE3 overexpression lines showed significantly more apoplastic ROS accumulation by the Amplex Red assay, along with a significant increased in cytosolic ROS levels, as measured using CM-H2DCFDA. In contrast, the *myb87-5* and *myb87-16* knockout mutants displayed reduced apoplastic and cytosolic ROS levels compared to the wild type **(Figure S8A-S8D)**. Lignin staining using the pyrimidine derivative C1 dye can specifically stain xylem cells (Bhalla et al. 2026) and its staining revealed significantly stronger fluorescence in the MYB87-OE2 and MYB87-OE3 lines, whereas the *myb87-5* and *myb87-16* mutants had significantly weaker lignin staining (REF) **(Figures S8E and S8F)**. These results indicate that MYB87 positively regulates ROS accumulation and lignification, supporting its role in promoting cell wall reinforcement during plant defence. Because ROS production and lignification are important components of defence against vascular pathogens, we next examined the role of MYB87 during *R. solanacearum* infection. During *R. solanacearum* infection, it secretes cell wall-degrading and modified enzymes, colonises the xylem, and causes bacterial wilt (Chachar et al. 2025; Kumar et al. 2017), making it an appropriate pathosystem for investigating the contributions of MYB87-regulated ROS, lignification, and cell wall-associated responses to vascular defence.

The role of MYB87 in resistance to *R. solanacearum* was evaluated by quantifying bacterial growth in leaves at 0 and 7 days post-inoculation (DPI). Compared with the wild type, the MYB87-OE2 and MYB87-OE3 overexpression lines showed less yellowing of the leaf at 7 DPI indicating enhanced resistance to *R. solanacearum*. In contrast, the *myb87-5* and *myb87-16* knockout mutants exhibited more yellowing of the leaf at 7 DPI and accumulated higher bacterial populations than the wild type, **(Figure 6A and 6B)**. Disease progression was also monitored by the percentage of wilted plants over time following *R. solanacearum* infection. The MYB87-OE2 and MYB87-OE3 overexpression lines exhibited a delay in disease symptom development compared with the wild type with wilting initiating later and a lower percentage of wilted plants observed throughout the infection period. In contrast, the *myb87-5* and *myb87-16* knockout mutants developed disease symptoms earlier or at a rate comparable to the wild type and reached complete wilting at 7 DPI **(Figure 6C)**. These observations demonstrated that overexpression of MYB87 enhances tolerance to *R. solanacearum* infection by delaying disease progression, whereas loss of MYB87 increases susceptibility to bacterial wilt. To understand the role of MYB87-mediated cell wall remodelling during pathogen infection, the lignification in root tissues following *R. solanacearum* infection was evaluated by staining root sections with the pyrimidine derivative C1 dye at 0- and 7-days post-inoculation (DPI). Compared with the wild type, the MYB87-OE2 and MYB87-OE3 overexpression lines exhibited significantly stronger fluorescence at both the time points, while *myb87-5* and *myb87-16* knockout mutants displayed significantly weaker lignin staining at both the DPI **(Figure 6D-6G)**. Also, xylem cells were intact in MYB87 overexpressing lines however *myb87* xylem cells were partially degraded.

**Figure 6.**
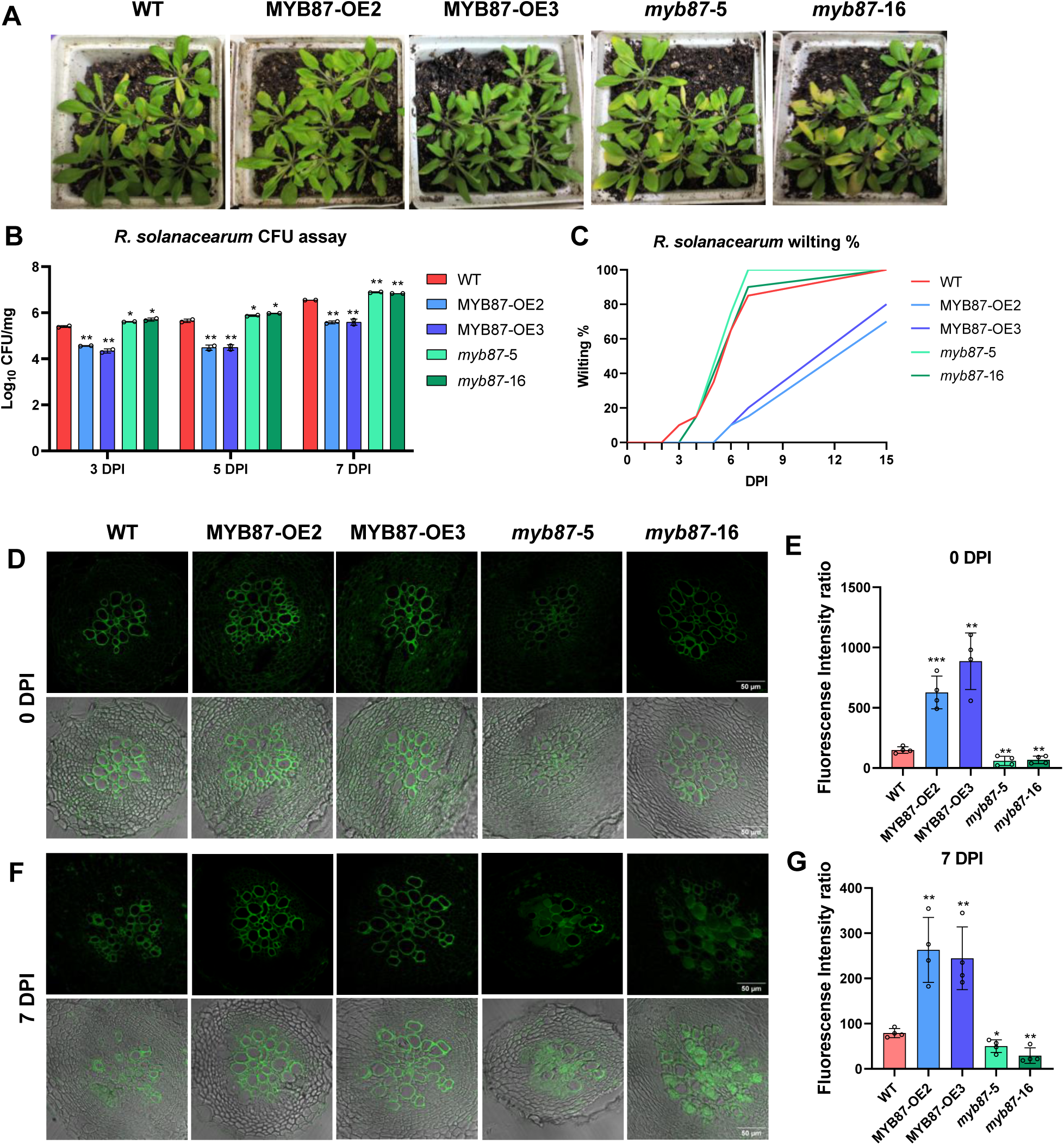
MYB87 enhances resistance to *Ralstonia solanacearum* and promotes lignification during infection. **(A)** Representative disease symptoms in 4-week-old WT, *MYB87-OE2*, *MYB87-OE3*, *myb87-5*, and *myb87-16* plants after *R. solanacearum* inoculation. **(B)** Bacterial populations recovered from leaves at 3-, 5-, and 7-days post-inoculation (DPI). **(C)** Disease progression was quantified as the percentage of wilted plants after *R. solanacearum* infection. **(D–G)** Lignin deposition and quantification in root tissues after *R. solanacearum* inoculation at 0 and 7 DPI. Using xylem-specific C1 fluorescent dye. Data represent the mean ± SD, *n* = 3-5 biological replicates. Student’s t-test at ***p ≤ 0.001, **p ≤ 0.01, *p ≤ 0.05. **Alt text:** Figure 6. Disease symptoms, bacterial populations and wilting rates demonstrate differences in susceptibility to *Ralstonia solanacearum* among wild-type, MYB87-overexpressing and mutant plants. Fluorescence imaging and quantification reveal differences in root lignin deposition before and after infection.

To monitor other matrix polysaccharide components during the infection, the immunolabeling of root sections was performed using the monoclonal antibodies LM11 (xylan specific), LM15 (xyloglucan specific), and LM20 (methyl esterified pectin specific) to examine pathogen-induced changes in cell wall polysaccharides following *R. solanacearum* infection. At 0 DPI, the MYB87-OE2 and MYB87-OE3 overexpression lines exhibited significantly lower fluorescent intensity ratio of xylan (LM11) compared with the wild type, whereas the *myb87-5* and *myb87-16* knockout mutants displayed higher intensity **(Figure S9A and S9B)**. This correlated with the total xylan content data in overexpressing and mutant lines. By 7 DPI, both MYB87-OE2 and MYB87-OE3 displayed significantly higher LM11 than the wild type, while the *myb87-5* and *myb87-16* mutants exhibited significantly reduced intensity **(Figures S9C and S9D)**. This may point less degradation of xylan, due to higher lignification in MYB87 overexpressing plants. While LM15 and LM20 labelling also showed similar results at all the time points **(Figures S10 and S11)**. These results indicate that MYB87 regulates pathogen-induced remodelling of xylan, xyloglucan, and pectin during *R. solanacearum* infection, supporting a role for MYB87 in coordinating dynamic cell wall modifications associated with disease resistance. Overall cell wall analyses suggested that MYB87 lignification and xylem cell integrity were maintained till 7-DPI in MYB87 overexpressing plants whereas MYB87 showed opposite trend. Immunolabeling study further revealed xylan, pectin and xyloglucan were less degraded in MYB87 overexpressing lines as compared to WT and *myb87*.

### Infection derived-soluble elicitors dynamically trigger the MYB87 promoter activity

Our initial findings showed that both *MYB87* expression and *MYB87* promoter activity are induced by DAMP treatments. Therefore, we investigated whether DAMPs generated during *R. solanacearum* infection could activate the *MYB87* promoter. To study this, we isolated soluble fraction containing mixture of mono or oligosaccharides and performed elicitor based transient assay using MYB87 promoter-driven GUS construct in wild type *A. thaliana* and *N. benthamiana*. Initially, we infiltrated pMYB87::GUS in Arabidopsis and Nicotiana leaf. After two days, we further infiltrated elicitor prepared from WT, MYB87-OE and *myb87* lines and observed GUS expression. In *A. thaliana*, infiltration of the 0 DPI soluble fraction resulted in a modest but significant increase in MYB87 promoter activity in the MYB87-OE2 and MYB87-OE3 lines isolated soluble sugars, whereas promoter activity was reduced in the *myb87-5* and *myb87-16* lines isolated soluble sugars **(Figure 7A and 7B)**. In contrast, the GUS activity was significantly increased across all genotypes isolated soluble fraction at the 7 DPI. However, promoter activity was reduced in the overexpression lines, whereas the mutant lines retained relatively higher promoter activity than the WT **(Figure 7C and 7D)**. This could be because lignification hindered cell wall degrading activity of *R. solanacearum* in overexpression MYB87 lines, and opposite effect was observed in *myb87* mutant lines.

**Figure 7.**
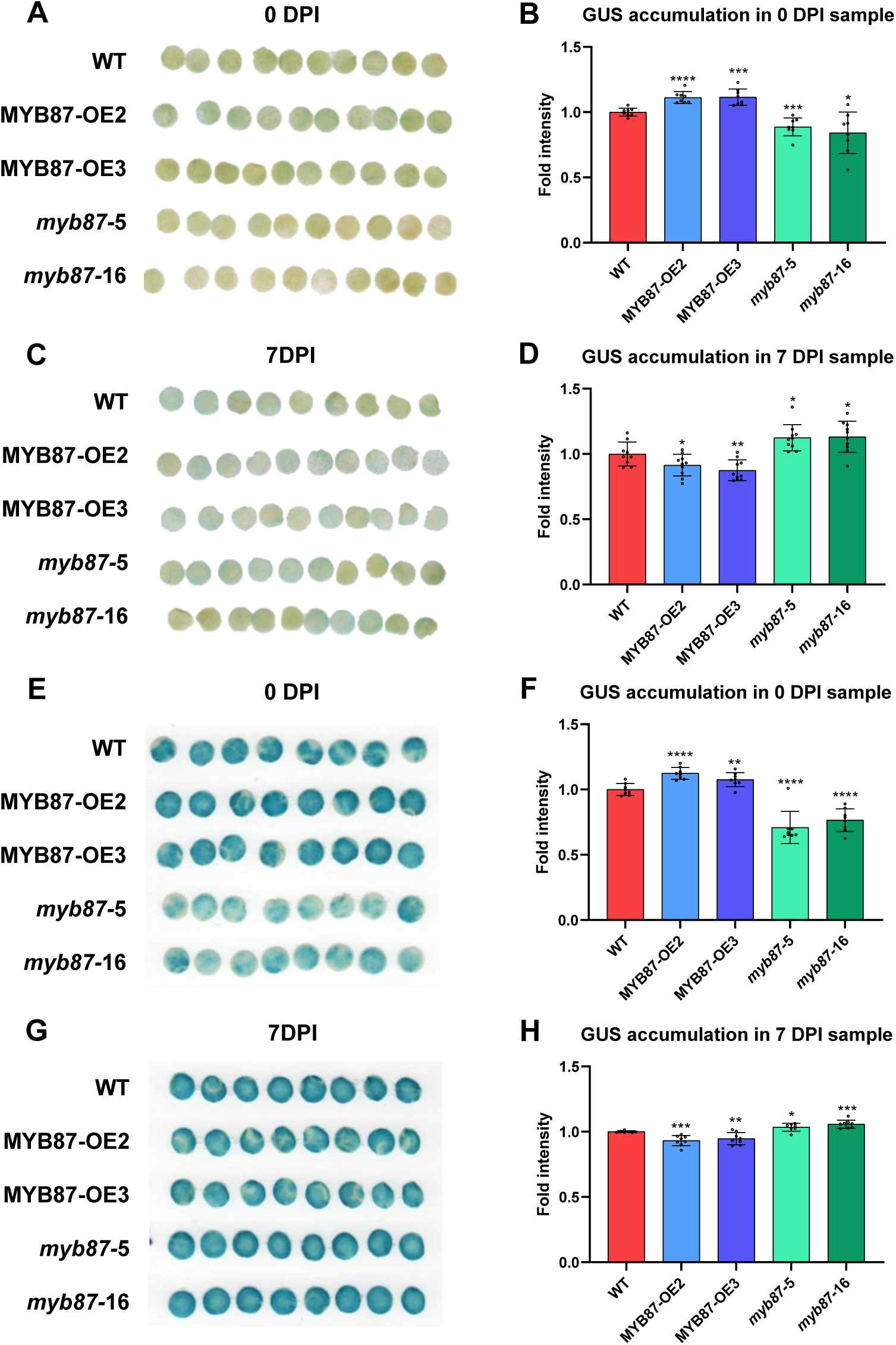
Infection-derived soluble factors activate the MYB87 promoter. **(A–H)** Transient p*MYB87::GUS* reporter assays following treatment with soluble fractions prepared from *R. solanacearum*-infected tissues collected at 0 and 7 days post-inoculation (DPI). **(A–D)** Arabidopsis and **(E–H)** Nicotiana. Data represent the mean ± SD, n = 8-10 biological replicates. Student’s t-test at ****p ≤ 0.0001, ***p ≤ 0.001, **p ≤ 0.01, *p ≤ 0.05. **Alt text:** Figure 7. GUS reporter assays show activation of the *MYB87* promoter by soluble fractions from *Ralstonia solanacearum*-infected tissues. *Arabidopsis* and *Nicotiana* leaves exhibit differences in promoter activity following treatment with fractions collected at 0- and 7-days post-inoculation.

A similar trend was observed in *N. benthamiana*, confirming that the pathogen-induced activation of the MYB87 promoter is not species-specific. The 0 DPI soluble fraction caused a slight induction of promoter activity in the overexpression lines and a reduction in the mutant lines **(Figure 7E and 7F)**. In contrast, the GUS activity was significantly increased across all genotypes 7 DPI isolated soluble fraction, but compared to WT, the promoter activity declined in the overexpression lines but slightly elevated in the mutant lines (**Figure 7G and 7H)**. The observation of activation of MYB87 promoter was consistent with our initial observation that MYB87 is activated by several oligosaccharides (**Figure 1**). Overall, these findings suggested that MYB87 promoter activity is dynamically regulated during *R. solanacearum* infection and is maximally induced by soluble factors present during the disease development. The conserved response in both *A. thaliana* and *N. benthamiana* suggests that pathogen-derived or host-released soluble elicitors generated during infection activate MYB87, suggesting its possible oligosaccharide dependent role in cell wall remodelling and defence responses.

## Discussion

The cell walls of plants act not only as fixed mechanical barriers but also as dynamic signalling networks which connect the condition of the extracellular matrix to transcriptional reprogramming (Bacete et al. 2018; Wan et al. 2021). If the glycans in the wall matrix are broken down by enzymes as a result of pathogen invasion, certain fragments are formed that function as damage-associated molecular patterns (DAMPs) and trigger pattern-triggered immunity (PTI) (Bacete et al. 2018; Dewangan et al. 2023). Xylo-oligosaccharides (XOS), in particular xylobiose (XB), lead to temporary early defence responses such as an increase in cytosolic Ca²⁺, bursts of reactive oxygen species (ROS), the activation of MAPKs, and the transcription of early marker genes such as *FRK1*, *WRKY29*, and *CYP81F2* (Dewangan et al. 2023; Mélida et al. 2020). However, the transcriptional mechanisms that lie downstream and link glycan perception to the long-term physical reinforcement of the cell wall have still not been elucidated. Our study demonstrates that transcription factor MYB87 functions as an early, highly specific transcriptional regulator downstream of XOS perception. MYB87 is expressed predominantly in roots, and altering its expression significantly affects root morphology. MYB87-overexpressing plants accumulate more lignin, alter oligosaccharides profile and ROS in roots, possibly through the direct regulation of genes involved in lignin biosynthesis, cell wall polysaccharide remodelling, and ROS homeostasis. These changes enhanced resistance to the soil-borne root pathogen *R. solanacearum*. Detailed anatomical observation root during infection further revealed oligosaccharide-dependent regulation of MYB87.

### MYB87 links XOS perception to direct transcriptional regulation of several cell wall and immunity related genes

In *A. thaliana* leaves exposed to XB, transcriptomic analysis found that *MYB87* was the significantly upregulated. While previous studies on MYB36 highlight its role as a tissue-specific, endodermis-localized master regulator of casparian strip formation (Reyt et al. 2020; Kamiya et al. 2015), MYB87 diverges from MYB36 by exhibiting rapid inducibility in response to glycan applications. Therefore, perception of XOS leads to a specific regulatory pathway involving MYB87 rather than inducing a broad stress response throughout the MYB family. Recent biochemical identification of LEUCINE-RICH REPEAT MALECTIN-LIKE (LRR-MAL) receptor kinases IGP1/CELLO-OLIGOMER RECEPTOR KINASE 1 (IGP1/CORK1), IGP3, and IGP4, all of which can recognise cello- and xylo-oligosaccharides (Bacete et al. 2022; Jiménez-sandoval et al. 2025; Patricia Fernández-Calvo et al. 2024). The structure of the LRR-MAL domain of IGP1/CORK1 in complex with cellotriose provides direct evidence that plant receptor kinases are capable of binding matrix glycans and triggering intracellular signalling cascades (Jiménez-sandoval et al. 2025). On this basis, the strong and rapid induction of *MYB87* suggests that it may function downstream of glycan perception. This is supported by activation of MYB87 promoter upon treatment with structural glycans such as xylotetraose (XT), xylohexaose (XH), cellobiose (CB), and arabinoxylo-triose (A3X) caused a significant increase in promoter activity when compared to the controls, with XB producing the strongest activation (**Figure 1C, 1D**). Also, MYB87 expression was activated after xylooligosaccharide treatment **(Figure S1C).** Moreover, heterologous expression in *N. benthamiana* demonstrated that the ability of glycan DAMPs to activate the promoter is conserved across species (**Figure 1E, 1F**). Therefore, it would be interesting to test IGP1 dependent role of MYB87 in future.

To find out whether MYB87 directly regulates downstream cell wall and defence genes, we combined in-silico structural modelling, molecular docking, biochemical binding assays, and transient transactivation analyses. The R2R3-MYB proteins can recognise specific cis-regulatory motifs by inserting their recognition helices in a sequence-specific way into the major groove of double-stranded DNA (Ogata and Morikawa 1994; Wang et al. 2020). Docking of candidate promoter sequences with the MYB87 R2R3 domain showed high-affinity binding to the TAACAA, AACCT and TAACCG motifs, with the docking scores ranging from −208.07 to −264.87 and the confidence scores between 0.76 and 0.91. The *QRT2* promoter fragment QRT2_Seq1 had the most favourable binding score. The AlphaFold-predicted structure of the MYB87–QRT2_Seq1 complex was similar to that of the crystal structure of *A. thaliana* WEREWOLF (WER) R2R3-MYB–DNA (PDB ID: 6KKS) (Wang et al. 2020), and the predicted DNA-binding region is conserved (**Figure S6A, S6B, S6C**). The recognition helices of the DNA-binding domain of MYB87 are inserted into the major groove of the DNA (**Figure S6B**). Residues Lys52, Arg55, Leu56, and Tyr61 from Helix 3, together with Asp102, Asn103, Lys106, Asn107, and Lys115 from Helix 6, were predicted to be involved in the interaction (**Figure S6A**). These residues correspond to those that interact with the canonical AACnG core sequence (Gubler, R Kalla, J K Roberts 1995; Jung et al. 2012; Lou et al. 2017; Ogata and Morikawa 1994). EMSA experiments confirmed direct physical binding *in vitro*, showing concentration-dependent mobility shifts as the concentration of the MYB87 protein was raised from 0 to 0.5 μM. Furthermore, transient transactivation assays performed in *N. benthamiana* demonstrated that co-expression of *35S::MYB87* with pTarget::GUS constructs resulted in a significant increase in GUS accumulation from the promoters of genes involved in lignin polymerisation (*LAC3*, *PRX9*, *UCC1*), matrix-modifying enzymes (*TBL31*, *XTH22*, *QRT2*), apoplastic oxidation machinery (*RHD2*), and immune transcription factors (*ERF1*, *ERF5*) (**Figure 4**). Together, these findings establish MYB87 as a previously unrecognized regulatory hub that translates oligosaccharide-derived cell-wall signals into coordinated wall reinforcement, matrix-polysaccharide remodeling, and immune activation.

### MYB87 coordinates root development, ROS homeostasis and lignin polymerisation

In an earlier study that employed a chimeric repressor known as *MYB87-SRDX*, severe dwarfism, stunted organs and altered wall assembly were seen, and it was therefore concluded that MYB87 is an essential regulator of cell wall structure (Fujiwara et al. 2014). It should, however, be noted that chimeric repressor domains can give rise to dominant-negative effects and can also inhibit other transcription factors that have the same preference for cis-elements. Under normal, non-stress conditions, the *myb87* CRISPR mutants displayed normal shoot expansion and a normal rosette leaf shape (**Figure 2D**), indicating that MYB87 is not required for general shoot development under the conditions examined. On the other hand, changes in MYB87 expression primary effected on root system architecture (RSA). Overexpression of MYB87 greatly reduced primary root length, increased root hair length and promoted lateral root formation. By contrast, the *myb87* knockouts had longer primary roots, shorter root hairs and a lower lateral root number (**Figure 2E–2J**). An analysis of the pMYB87::GUS lines revealed that the promoter was strongly active in the leaf veins, in the xylem vasculature, and in the developing lateral root primordia (**Figure S2**). The functional role of MYB87 in root development in comparison with closest homolog MYB36, also regulates root differentiation. Previous studies demonstrated that MYB36 controls endodermal differentiation and casparian strip formation by regulating genes including CASP1, CASP3, CASP5, ESB1, and PER64 (Liberman et al. 2015). MYB36 also regulates lateral root primordium boundaries through the control of peroxidase genes involved in ROS homeostasis (Fernández-Marcos et al. 2017). In contrast to the established functions of MYB36 in endodermal differentiation and root barrier formation, MYB87 altered multiple RSA traits, including root hair elongation and lateral root formation. These findings suggest that MYB87 contributes to root architectural regulation, although its downstream targets and the potential mechanism by which MYB87 regulates root architecture may be investigated in future.

The role of the genes controlled by MYB87 thus confirms its position within the cell wall regulatory network. Unlike the main secondary wall transcription factors VND6/VND7 and SND1/MYB46/MYB83, which activate early monolignol biosynthetic genes such as *PAL1*, *4CL1*, and *CCR1* (Chen et al. 2019; Jin et al. 2025), MYB87 instead targets downstream apoplastic and matrix-associated components. It can directly activate LAC3, promoting lignin polymerisation and deposition in the cell wall, restricting infection by the necrotrophic fungal pathogen *R. solani,* and enhancing defence (Datta et al. 2026; Zhuang et al. 2020). Similarly, *PRX9* is also involved in the oxidative polymerisation of monolignols in the apoplast (Rojas-murcia et al. 2020), as well as *UCC1*, an apoplastic phytocyanin associated with localised lignification in casparian strip nanodomains (Reyt et al. 2020). This mode of regulation could enable the rapid deposition of phenolic polymers without the need to fully reactivate the upstream monolignol biosynthetic pathway. At the same time, the direct activation of *RHD2/RBOHC* results in apoplastic ROS production, providing the H₂O₂ substrate that PRX9 requires for oxidative cross-linking (Rojas-murcia et al. 2020). In line with this mechanism, the amplex red and CM-H2DCFDA fluorescence assays showed that the *MYB87-OE* lines had higher levels of apoplastic and cytosolic ROS respectively, while the *myb87* mutants exhibited lower ROS levels (**Figure S8A–S8D**).

Biochemical and FTIR/PLS-DA analyses demonstrated genotype-dependent differences in the composition of the extracellular matrix (**Figure 5**) (Das et al. 2024). In the leaves and the roots, overexpression of MYB87 increased lignin content (**Figure 5D, S8E and S8F**). However, crystalline cellulose, hemicellulosic glucose, galactose, fucose, and rhamnose content was reduced in MYB87 OE plants (**Figure 5F, 5H and 5M**). Conversely, the *myb87* mutants had reduced lignin and increased levels of crystalline cellulose, uronic acid, and total sugars (**Figure 5D–5G**, **Figure 5L**). The fact that these reciprocal changes correspond to alterations in how carbon is allocated between the synthesis of the polysaccharide matrix and the deposition of phenolic polymers is noteworthy. As lignification increases and xylan is modified, there is less carbon flow available for the formation of cellulose and pectic homogalacturonan. A similar kind of compensatory wall remodelling has also been found in cell wall integrity-impaired *isoxaben-resistant* (*ixr*) and *procuste1* (*prc1*) mutants, which accumulate lignin and pectin as a result of their mechanical defects (Gallego-Giraldo et al. 2020; Gallego-Giraldo et al. 2018). MYB87 may be directly promoting lignification through LAC3, PRX9 and UCC1. It might be also remodeling pectin, xyloglucan and xylan through *QRT2*, *XTH22*, and *TBL31. TBL31* is concerned with the 3-O-monoacetylation of xylan, a modification that can influence hydrogen bonding with cellulose microfibrils (Yuan et al. 2016). *QRT2* encodes polygalacturonase sand may assist in localised cell separation during the emergence of lateral roots by releasing oligogalacturonides (OGs) which are involved in immune signalling (Ogawa et al. 2009; Voxeur et al. 2019). *GELP38* is associated with root suberin polymerisation and with the turnover of the lipid matrix (Ursache et al. 2021), while *XTH22/TCH4* affects xyloglucan cross-linking and wall extensibility under stress conditions (Zhang et al. 2022). Furthermore, MYB87 enhances the expression of *PGSIP3*, a Golgi glucuronosyltransferase that takes part in xylan biosynthesis (Oikawa et al. 2010); *BXL2*, a β-xylosidase linked to cell wall saccharification (Ohtani et al. 2017); *THESEUS1*, a receptor kinase that detects cell wall integrity (Zwartkruis and Vandegehuchte 2026). *ACS6*, a rate-limiting enzyme in the biosynthesis of ethylene (Rodrigues-pousada et al. 1993); and *CCR2*, a defence-related cinnamoyl-CoA reductase (Lauvergeat et al. 2001). The direct activation of *ERF1* and *ERF5* also links physical wall remodelling with hormone-mediated immune signalling (Dubois et al. 2015; Fujimoto et al. 2000; Jan et al. 2026). This broad range of regulatory functions distinguishes MYB87 from MYB15, which regulates defence-induced lignification by activating core monolignol biosynthetic genes such as *CAD* and *COMT* when fungi attack (Chezem et al. 2017), and MYB36, which controls the assembly of the endodermal Casparian strip through *CASP1*, *PER64* and *ESB1* (Kamiya et al. 2015). Notably, MYB36 establishes its role in driving developmental, endodermis-confined Casparian strip lignification and suberization (Kamiya et al. 2015; Reyt et al. 2020; Ursache et al. 2021). MYB87 instead operates a much broader, stress-inducible transcriptional network that coordinates apoplastic oxidation, matrix modification, and immune signaling downstream of glycan perception throughout vascular and foliar tissues. However, future studies generating higher-order mutants that combine *myb87* with mutations in its downstream targets will be required to genetically untangle how MYB87 and its target network coordinate cell-wall remodelling.

### MYB87 positively regulates plant immunity by dynamically modulating the cell wall, possibly through an oligosaccharide dependent manner

The role of MYB87 dependent cell wall remodelling with regard to protection was studied by infecting plants with the soil-dwelling vascular pathogen *R. solanacearum*. This pathogen enters through root wounds or at the places where lateral roots appear, colonises the xylem vessels, and produces CWDEs these are endoglucanases, pectin methylesterases and xylanases which degrade the vessel walls and result in systemic bacterial wilt (Chachar et al. 2025; Kumar et al. 2013, 2017). The lines in which MYB87 was overexpressed (OE) had lower bacterial levels at 3, 5 and 7 days after inoculation (DPI), less leaf chlorosis at 5 DPI, a slower development of wilting, and enhanced xylem lignification (**Figure 6A–6G; Figure S8E, S8F**). In contrast, the *myb87* mutants displayed severe chlorosis, reduced vascular lignification, higher bacterial populations, and 100% mortality by 15 DPI. Therefore, these results demonstrate that MYB87-dependent transcriptional remodelling is linked to increased resistance to invasion by vascular pathogens. Further investigation into wall remodelling caused by MYB87 revealed that this process is dynamic when infection occurs. The monoclonal antibodies LM11, LM15, and LM20 were used to detect xylan, xyloglucan, and methyl-esterified pectin, respectively (**Figures S9-S11**). At 0 DPI, the *MYB87-OE* lines exhibited a lower fluorescence intensity ratio in relation to LM11, a result that is consistent with the baseline structural differences (**Figures S9A and S9B**). By 7 DPI, however, the xylem tissues of the *MYB87-OE* lines still had a significantly higher LM11 intensity compared to those of the WT (**Figures S9C and S9D**), which shows that xylan degradation is reduced following infection. In the *myb87* mutants, the reduced LM11 intensity at 7 DPI is in line with a more extensive enzymatic breakdown of xylan by the bacterial CWDEs (**Figures S9C and S9D**). This change is further reflected and supported by the xyloglucan specific antibody LM-15, methyl esterified specific antibody LM-20 tagged fluorescence intensity (**Figures S10-S11**). The response of cell wall homeostasis during pathogen invasion is intricate due to the involvement of numerous elements. Nonetheless, a regulated modification in lignification might serve as an advantageous approach to mitigate various stress types. Indeed, our previous research and as well as finding from other studies had demonstrated that plants overexpressing MYB46 are capable of enduring water stress and rhizobium colonisation (Han et al. 2022; Sharma et al. 2025). However, more systematic studies are necessary to understand role of lignification in different kinds of stresses.

These changes in cell wall MYB87 OE lines and *myb87* could be driven by oligosaccharides generated during infection. The soluble fractions of the cell wall extracted from infected tissue at 0, and 7 days after infection (DPI) were capable of activating the *MYB87* promoter in transient GUS assays in both *A. thaliana* and *N. benthamiana*, the fraction from 7 DPI inducing the more promoter activation in all genotypes (**Figure 7**). In *A. thaliana*, 0 DPI soluble fraction has in a significant increase in MYB87 promoter activity in the MYB87-OE lines, whereas promoter activity was reduced in the *myb87-5* and *myb87-16* mutants **(Figure 7A and 7B)**. In contrast, the GUS activity was significantly increased across all genotypes isolated soluble fraction at the 7 DPI. But has a opposite trend, the promoter activity was reduced in the overexpression lines, while the mutant lines have relatively higher promoter activity compared to the wild type **(Figure 7C and 7D)**. A similar trend was observed in *N. benthamiana*, confirming that the pathogen-induced activation of the MYB87 promoter is not species-specific **(Figure 7E and 7F)**. This offers evidence for a self-limiting feedback mechanism in which the degradation of the cell wall as a consequence of infection generates the signal that leads to activation of MYB87.

Throughout the infection process, bacterial CWDEs can degrade vascular xylan, leading to the release of soluble XOS fragments into the apoplast. These fragments have the potential to trigger the expression of MYB87 via cell-surface LRR-MAL receptors (Bacete et al. 2022; Fernández-Calvo et al. 2024; Jiménez-sandoval et al. 2025). This expression can enhance vascular lignification through LAC3, PRX9, and UCC1, stimulate ROS production via RHD2, and facilitate matrix remodeling through TBL31, QRT2, and XTH22. As the strengthened xylem walls inhibit further CWDE activity, the release of additional soluble oligosaccharides might diminish, leading to a decrease in promoter activation by 7 DPI **(Figure 7).** Nonetheless, a thorough examination of DAMPs generated during infection, their ability to elicit responses against MYB7, and the subsequent mechanisms can be explored by investigating the role of downstream targets in immunity.

Collectively, our findings identify MYB87 as an OS-inducible transcription factor that play vital role in root development and defence. MYB87 is preferentially expressed in root vasculature and developing lateral root primordia, where it restricts primary root elongation while promoting lateral root formation and root hair growth. Mechanistically, MYB87 directly activates genes involved in lignin polymerisation (*LAC3*, *PRX9*, and *UCC1*), ROS production (*RHD2*), matrix polysaccharide remodelling (*TBL31*, *QRT2*, and *XTH22*), and immune signalling (*ERF1* and *ERF5*). Consequently, MYB87 overexpression increases ROS accumulation and lignification, preserves xylan, xyloglucan, and pectin epitopes during *R. solanacearum* infection, reduces bacterial proliferation, and delays wilt development, whereas *myb87* mutants show the opposite phenotypes. The activation of the *MYB87* promoter by soluble fractions from infected tissues further supports a feedback model in which pathogen-induced wall degradation releases oligosaccharide signals that induce MYB87-dependent reinforcement of vascular cell walls and thereby restrict bacterial wilt which is depicted in the model **(Figure 8).**

**Figure 8.**
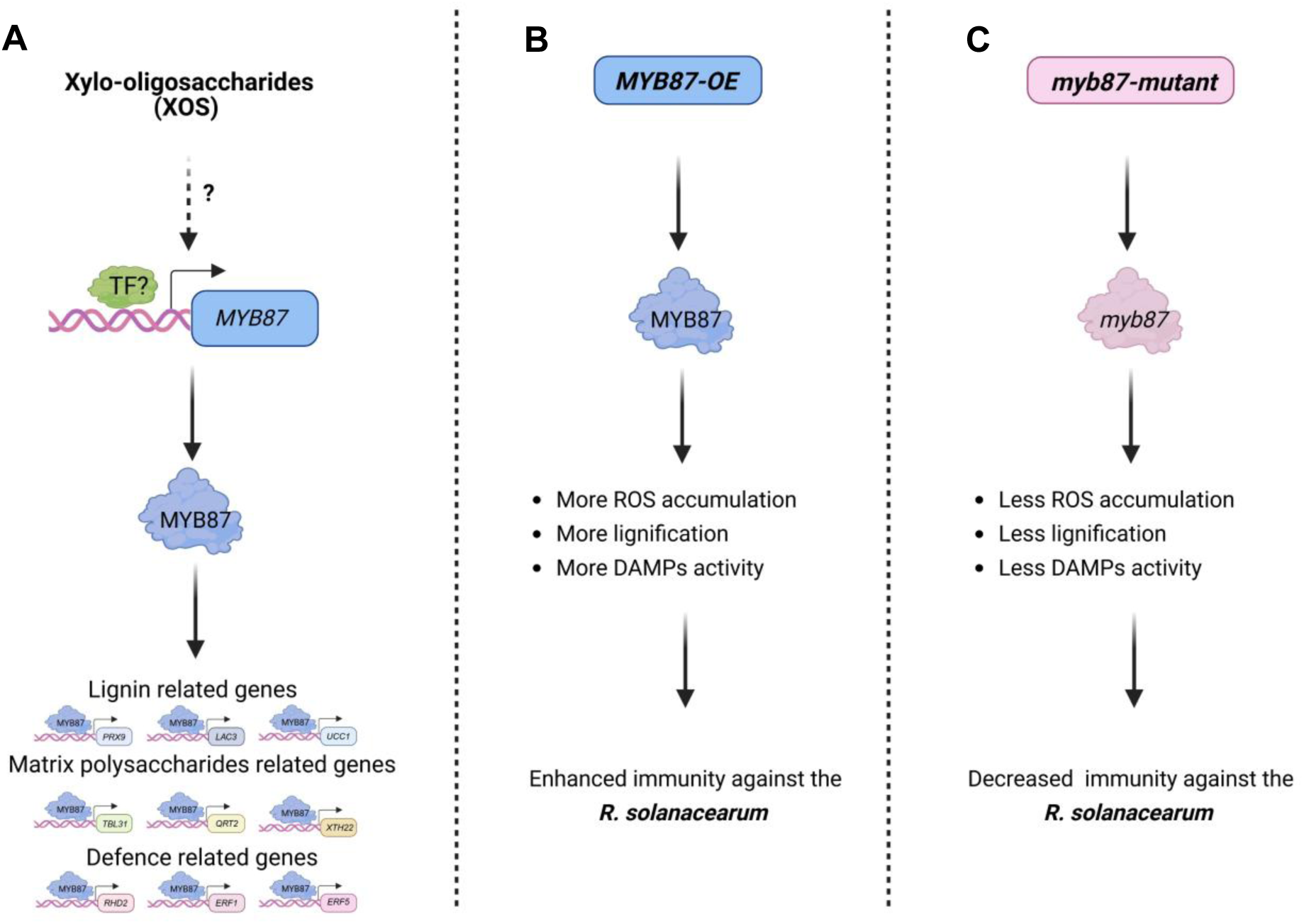
Proposed model of the role of MYB87 in Oligosaccharide (OS)-mediated defence responses to *Ralstonia solanacearum*. (A) OS induces MYB87 expression by unknown mechanism, which in turn mediates MYB87-dependent regulation of lignin-related, matrix polysaccharide-related and defence-related genes. (B) The MYB87-overexpressing (MYB87-OE) lines show increased ROS accumulation, enhanced lignification, and increased DAMP activity, resulting in enhanced resistance to *R. solanacearum*. (C) The *myb87* mutant plants accumulated lower ROS, reduced lignification, and reduced DAMP activity, and are therefore more susceptible to *R. solanacearum*. *PRX9 - PEROXIDASE9, LAC3 - LACCASE3, UCC1 - UCLACYANIN1, TBL31 - TRICHOME BIREFRIEGENCE LIKE31, QRT2 - QUARTET2, XTH22 - XYLOGLUCAN ENDOTRANSGLUCOSYLASE/HYDROLASE 22, RHD2 - ROOT HAIR DEFECTIVE2, ERF - ETHYLENE-RESPONSIVE TRANSCRIPTION FACTOR.* ROS – Reactive Oxygen Species, DAMPs – Damage Associated Molecular Patterns. **Alt text:** Figure 8. Proposed model illustrating oligosaccharide-induced MYB87 expression and MYB87-mediated regulation of cell wall remodelling and defence genes. MYB87 overexpression promotes ROS accumulation, lignification and DAMP activity, enhancing resistance to *Ralstonia solanacearum*, whereas MYB87 deficiency reduces these responses and increases susceptibility.

## Authors contributions

BPD performed most of the experiments with help from other authors. SD performed molecular docking, protein expression and purification. RK performed the *R. solanacearum* infection assay. VK and GJ supervised protein related and *R. solanacearum* infection-related work respectively. BPD and PA-MP wrote the manuscript with input from all the authors. PM-AP secured funding, conceptualized and designed the research.

## Acknowledgments

We would like to thank Centyl Biotech Private Limited for RNA sequencing analysis, the Regional Centre for Biotechnology (RCB)-Advanced Technology Platform Centre (ATPC) sequencing platform mass-spectrometry data analysis, the RCB-Microscopy facility, the National Institute of Plant Genome and Research (NIPGR)-mass spectroscopy facility, and the RCB-Central Instrumentation Facility (CIF). We would like to thank Dr Subramanian Sankaranarayanan and Dr Sriram Kanvah from IIT Gandhinagar, Gujarat, India for providing the C1-pyrimidine derivative dye. We would like to thank Medha Noopur (RCB) for the help during the EMSA analysis.

## Supplementary material online

**Figure S1.** Selective induction of MYB87 among related R2R3-MYB transcription factors.

**Figure S2.** Spatial expression pattern of MYB87.

**Figure S3.** Representation of deletion in loss-of-function lines of MYB87.

**Figure S4.** Validation of MYB87-responsive cell wall- and defence-associated genes in leaves.

**Figure S5.** Representative illustration for transactivation analysis

**Figure S6.** Molecular docking of MYB87 with target-gene promoter sequences and structural comparison with WER.

**Figure S7.** PCR-amplified products and purification of MYB87 wild-type proteins for EMSA analysis

**Figure S8.** MYB87 promotes ROS accumulation and lignification.

**Figure S9.** MYB87-dependent changes in xylan labelling during *R. solanacearum* infection.

**Figure S11.** MYB87-dependent changes in homogalacturonan labelling during *R. solanacearum* infection.

**Table S1.** Transcriptomic analysis of four-week-old MYB87-overexpressing rosette leaf samples normalised to WT (Col-0).

**Table S2.** Differentially expressed genes involved in cell wall organisation or biogenesis in four-week-old MYB87-overexpressing rosette leaves, normalised to WT (Col-0).

**Table S3.** Differentially expressed genes related to stress response in four-week-old MYB87-overexpressing rosette leaves, normalised to WT (Col-0).

**Table S4.** Promoter sequences used for the protein-DNA docking

**Table S5.** Promoter sequences used for protein-DNA docking analysis.

**Table S6.** Mass spectrometry data analysis of MYB87 protein.

**Table S7.** Primers used for gene cloning, Overexpression/CRISPR knockout line generation, promoter cloning, and qPCR analysis.

## Data availability

All data generated and analysed in this study are available within article and supplementary files.

## Consent for publications

All authors agree for publication

