## Supplementary figures for "MYB87 regulates cell wall remodeling and imparts immunity against *Ralstonia solanacearum* in an oligosaccharide-dependent manner"

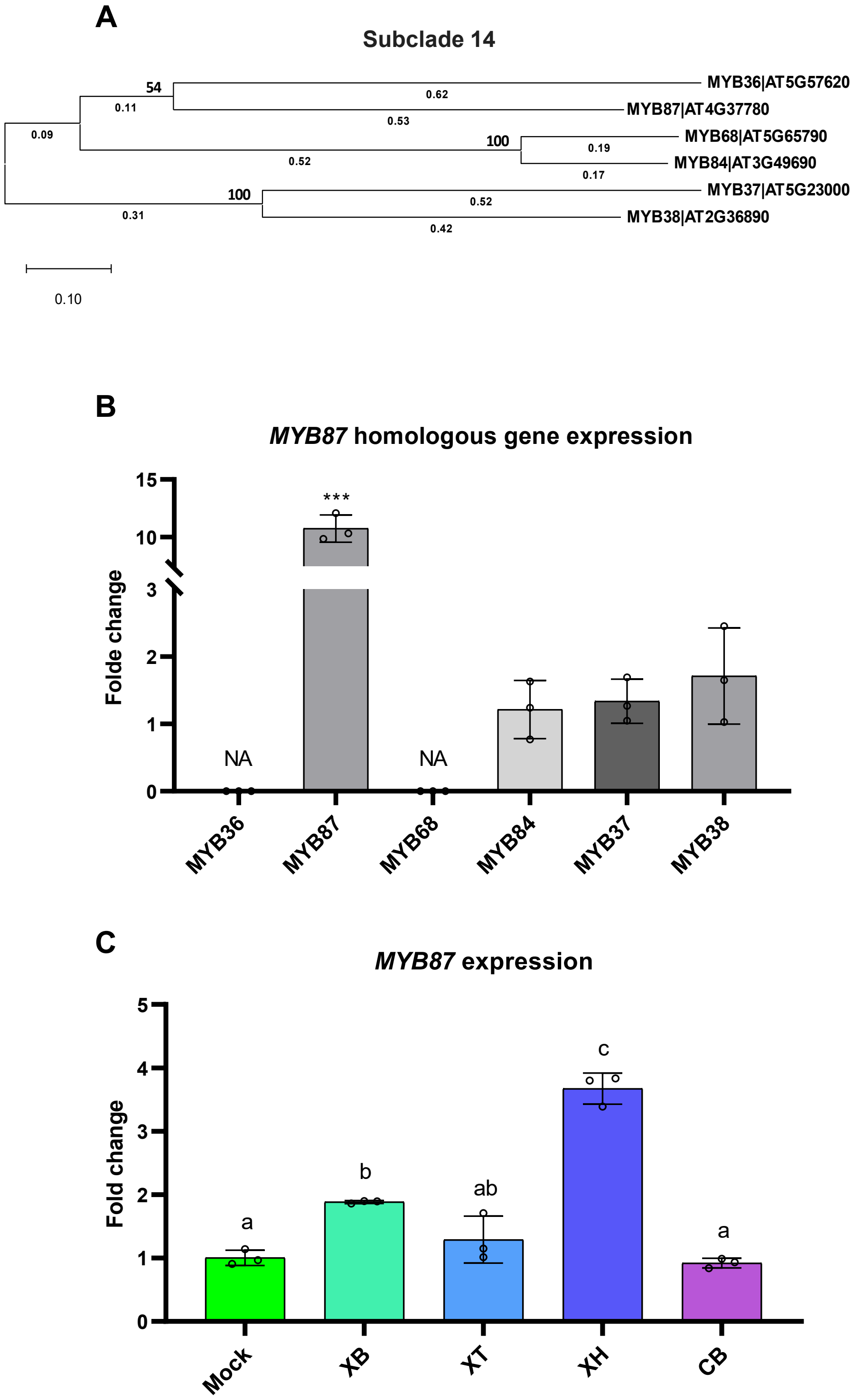


**Supplementary Figure 1. Selective induction of MYB87 among related R2R3-MYB transcription factors.**

**(A)** Phylogenetic analysis of MYB87 and its homologs based on amino acid sequences using MEGA11. **(B)** Comparative transcript abundance of *MYB87*, *MYB36*, *MYB37*, *MYB38*, *MYB68*, and *MYB84* in Arabidopsis rosette leaves 30 min after treatment with 100 µM xylobiose (XB) or mock solution, as determined by RNA-seq (C) The expression of *MYB87* in Arabidopsis rosette leaves 30 min after treatment with 100 µM of XB, xylotetraose (XT), xylohexaose (XH) and cellobiose (CB) or mock solution, as determined by RNA-seq. Data represent the mean ± SD; n = 3 biological replicates for *MYB87* homologous gene expression. Student’s t-test at ***p ≤ 0.001. Data represent the mean ± SD (n = 3 biological replicates) for *MYB87* expression, and different letters indicate statistical significance, determined by one-way ANOVA followed by Tukey’s post hoc test ($\alpha = 0.05$).

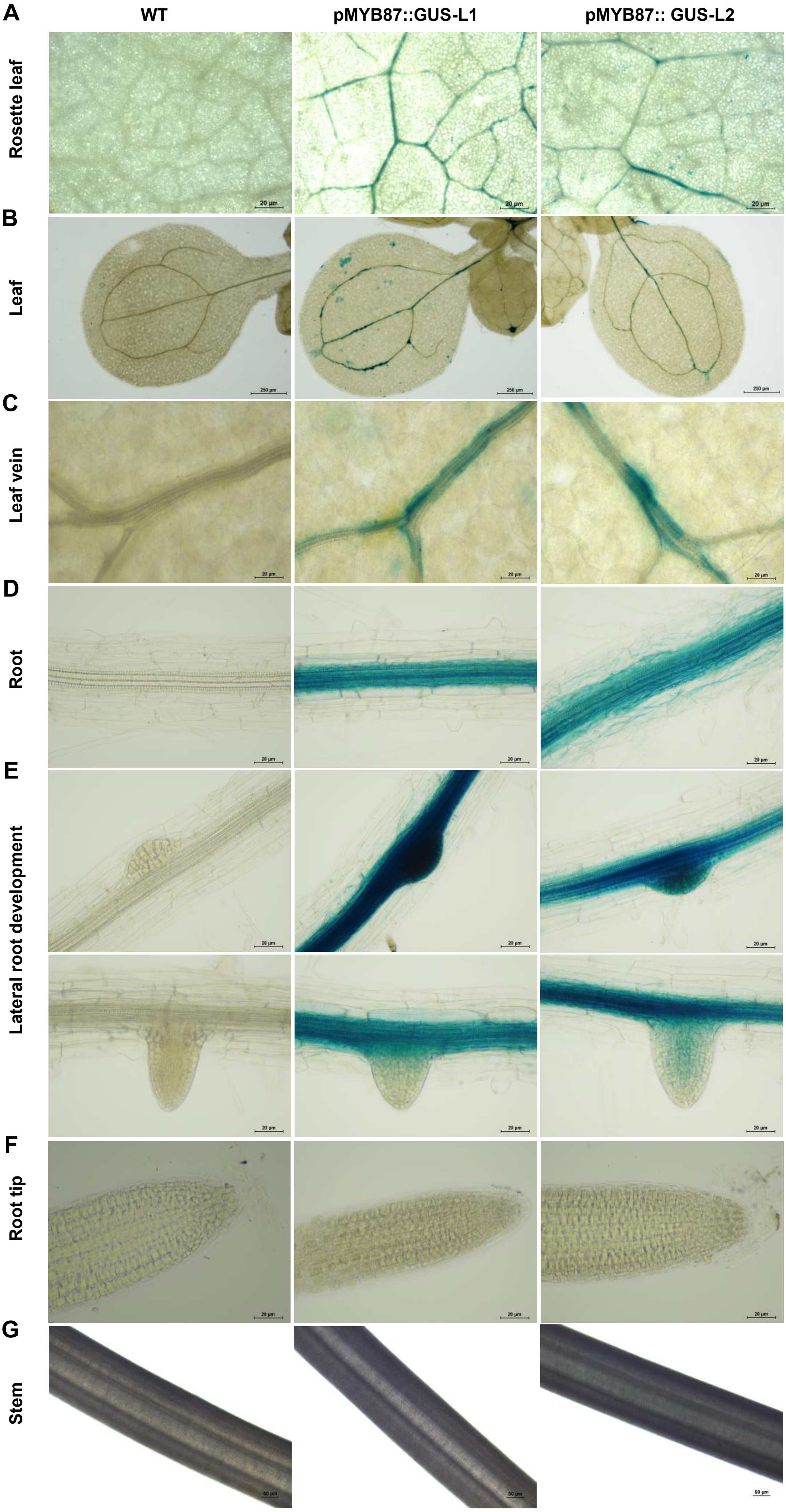


**Supplementary Figure 2. Spatial expression pattern of MYB87.**

**(A-G)** Histochemical GUS staining of stable *A. thaliana pMYB87:GUS* transgenic plants showing promoter activity in the leaf, roots and stem in two independent transgenic lines.

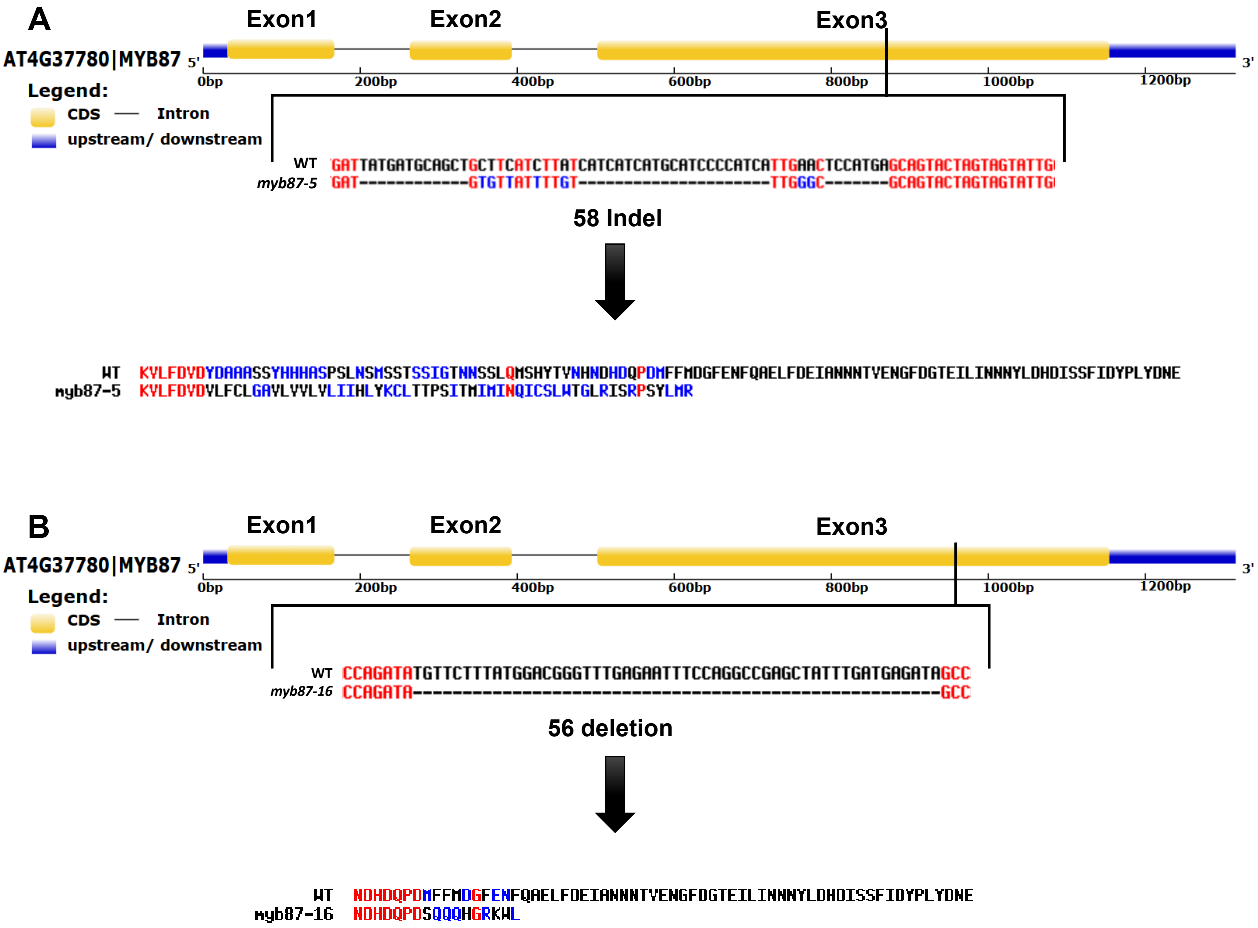


**Supplementary Figure 3. Representation of deletion in loss-of-function lines of MYB87.**

**(A, B)** Genotyping and sequence analysis confirmed the presence of targeted mutations in the *MYB87* locus in CRISPR/Cas9-generated *myb87-5* and *myb87-16* mutant lines.

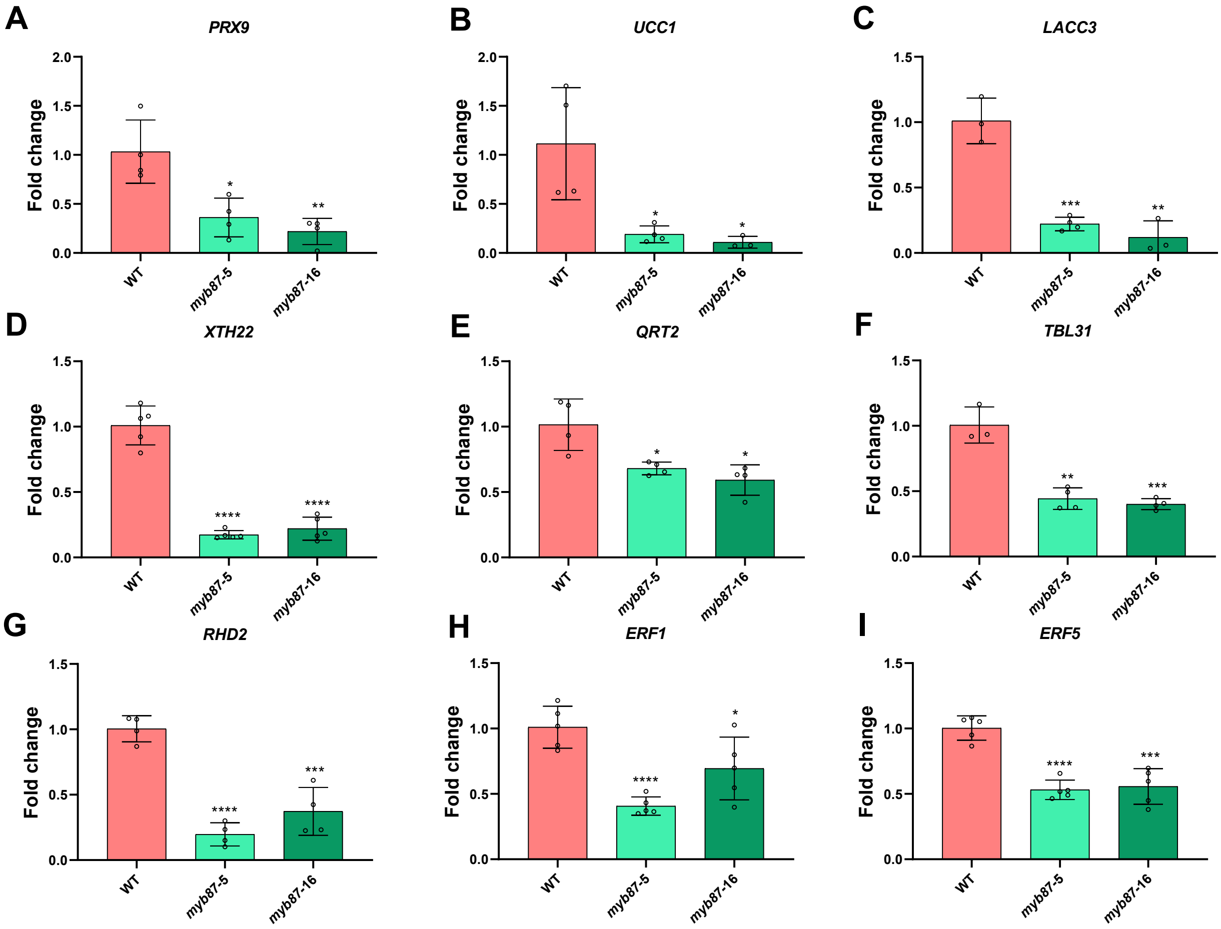



**Supplementary Figure 4. Validation of MYB87-responsive cell wall- and defence-associated genes in leaves.**

**(A–I)** RT-qPCR analysis of selected MYB87-responsive genes in leaves of 4-week-old WT, *MYB87-OE2*, *MYB87-OE3*, *myb87-5*, and *myb87-16* plants. Genes analyzed include *PRX9, UCC1, LAC3, XTH22, GELP38, TBL31, RHD2, ERF1,* and *ERF5*. Transcript abundance was normalised to WT using ACTIN as a reference gene. Data represent the mean ± SD, $n$ = 4-5 biological replicates. Student’s t-test at ****$p \leq 0.0001$, ***$p \leq 0.001$, **$p \leq 0.01$, *$p \leq 0.05$.

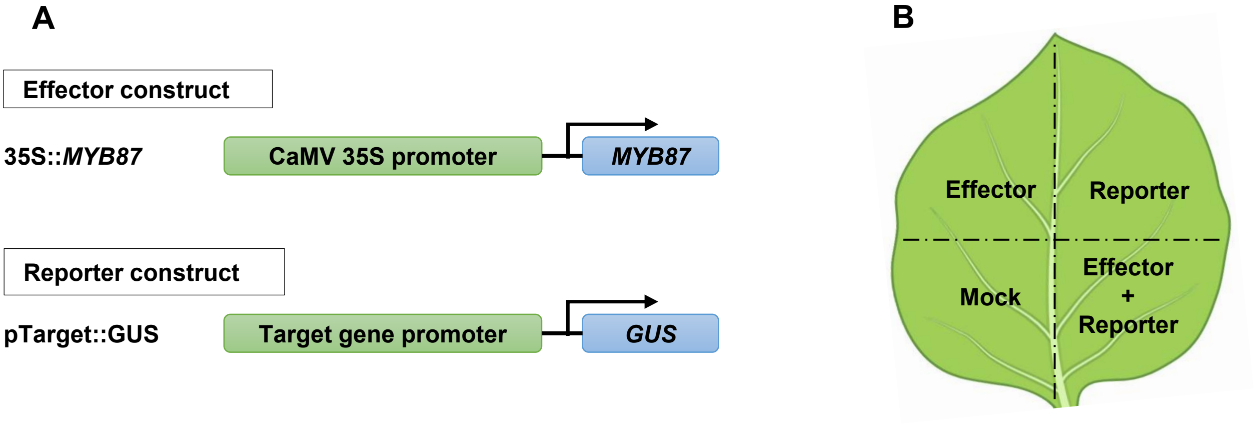


**Supplementary Figure 5. Representative illustration for transactivation analysis**

(A) Represents the 35S::*MYB87* as an effector construct and the candidate gene promoter pTarget::GUS as a reporter construct. (B) Illustrates the *N. bentamiana* leaf with different infiltration points for the Mock, effector construct, reporter construct and effector + reporter construct.

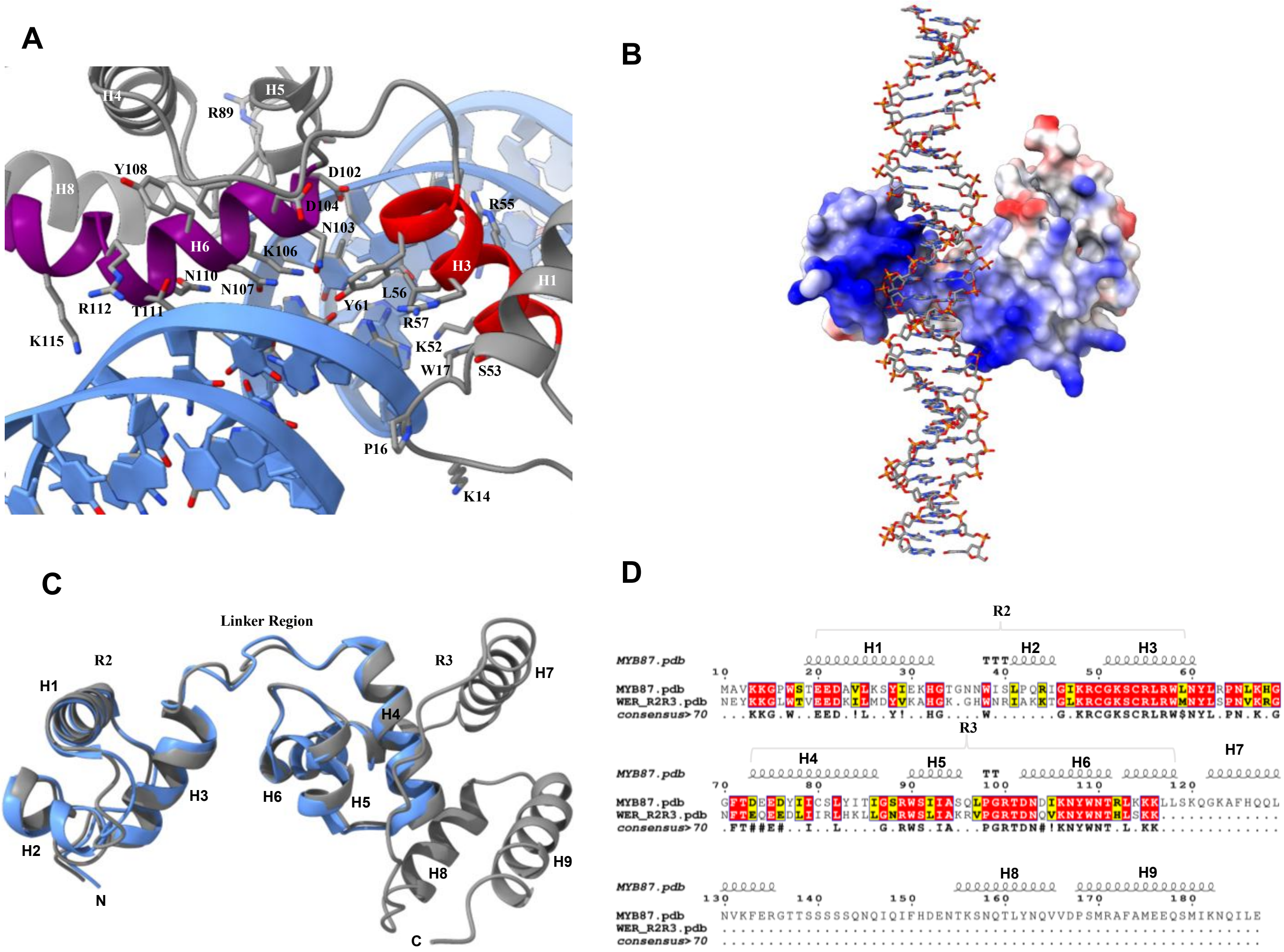


**Supplementary Figure 6. Molecular docking of MYB87 with target-gene promoter sequences and structural comparison with WER.**

**(A)** Interacting residues of the predicted MYB87–QRT2_Seq1 interface. Residues Tyr61, Leu56, Arg55, and Lys52 in H3, together with Asp102, Asn103, Lys106, Asn107, and Lys115 in H6, constitute the major predicted DNA-interacting residues. **(B)** Surface charge representation of the MYB87–QRT2_Seq1 promoter complex showing binding of MYB87 within the DNA major groove. **(C)** Superposition of the AlphaFold-predicted MYB87 structure (Grey) with the crystal structure of Arabidopsis WER R2R3-MYB (PDB ID: 6KKS; blue). The MYB87 model comprises residues 10–187. The two structures are very similar, with an RMSD of 1.026 Å. **(D)** Structure-based sequence alignment of the MYB87 and WER-R2R3 (PDB ID: 6kks). The alignment derived from the superposition in Figure S5C, obtained with the MUSTANG algorithm, was visualised with ESPript 3.0 to prepare a sequence alignment diagram.

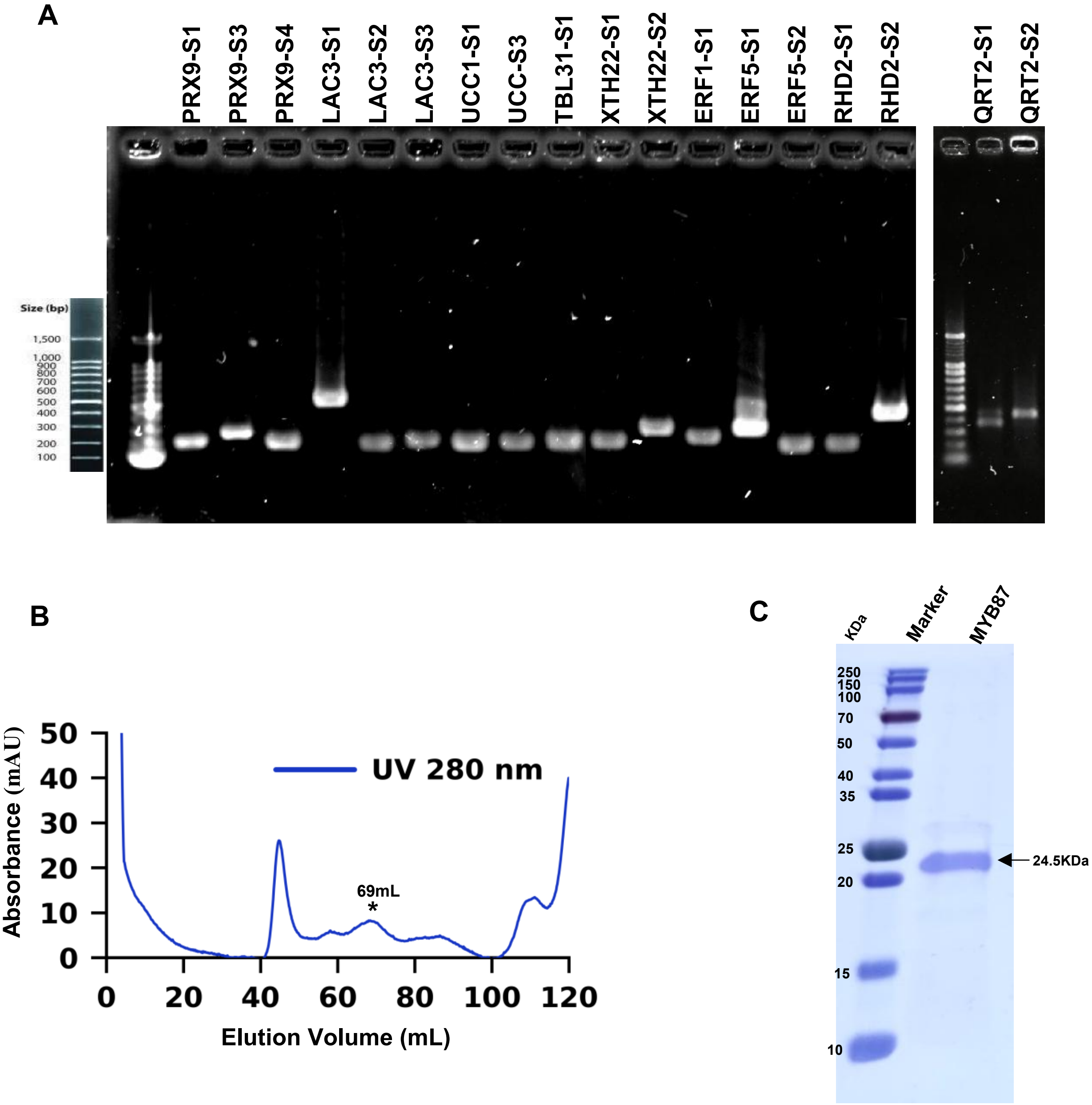



**Supplementary Figure S7. PCR-amplified products and purification of MYB87 wild-type proteins for EMSA analysis**

(A) Agarose gel image showing the various amplified products from the candidate gene promoters having the probable binding site for MYB87. (B) Size-exclusion chromatography of purified MYB87 wild-type protein following affinity chromatography. MYB87 eluted at 69 mL, consistent with a monomeric state. (C) Purified MYB87 protein was analysed by 15% SDS-PAGE, showing a distinct band at approximately 24.5 kDa, corresponding to the expected molecular weight of MYB87.

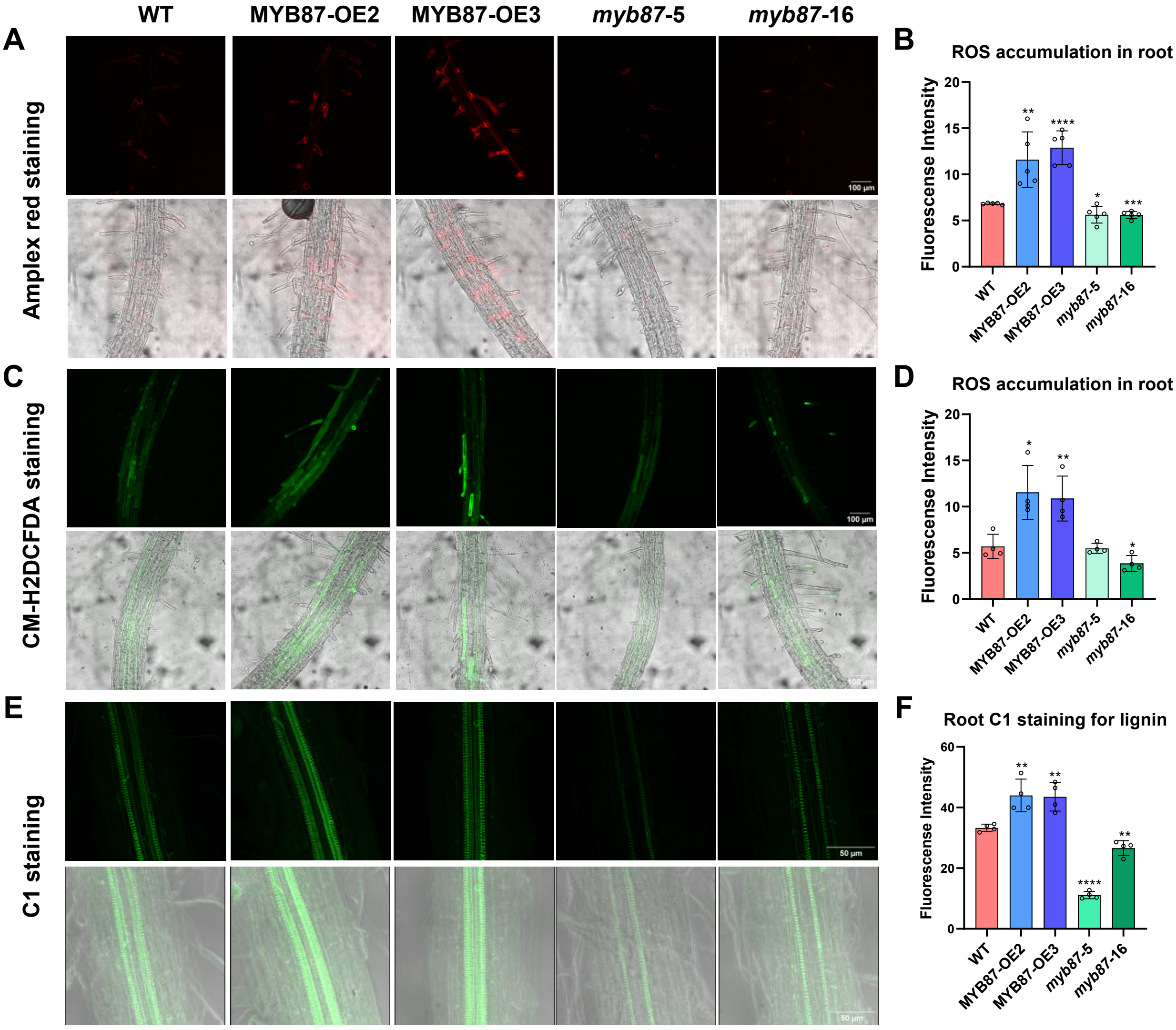


**Supplementary Figure S8. MYB87 promotes ROS accumulation and lignification.**

ROS accumulation in 10-day-old *Arabidopsis thaliana* seedlings of WT, *MYB87-OE2*, *MYB87-OE3*, *myb87-5*, and *myb87-16* plants. **(A, B)** Apoplastic ROS measured by Amplex Red fluorescence and quantification of fluorescence intensity. **(C, D)** Cytosolic ROS measured by CM-H2DCFDA fluorescence and quantification. **(E, F)** C1 dye fluorescence indicates lignin-associated accumulation and its quantification. Data represent the mean ± SD, $n$ = 4-5 biological replicates. Student’s t-test at ****$p \leq 0.0001$, ***$p \leq 0.001$, **$p \leq 0.01$, *$p \leq 0.05$.

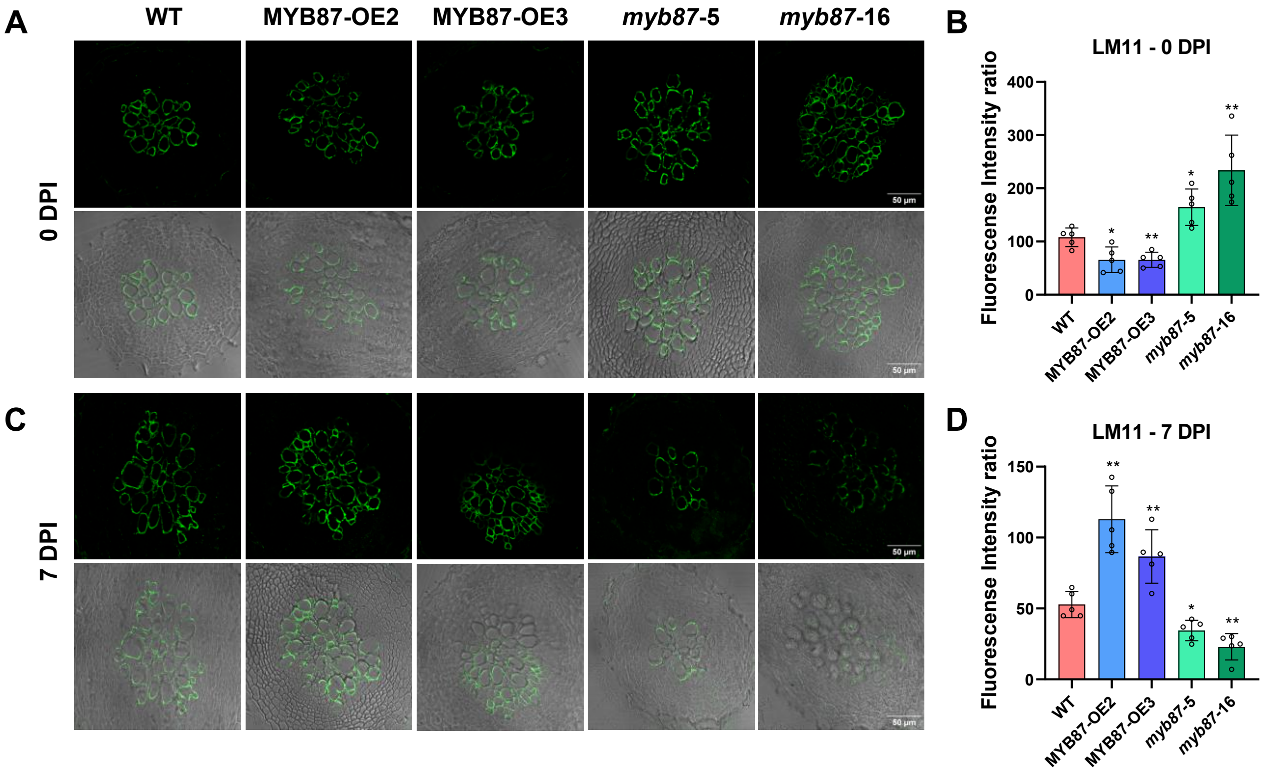


**Supplementary Figure S9. MYB87-dependent changes in xylan labelling during *R. solanacearum* infection.**

**(A–D)** Immunolabeling of xylan in root sections from WT, *MYB87-OE2*, *MYB87-OE3*, *myb87-5*, and *myb87-16* plants using the LM11 monoclonal antibody at 0 and 7 days post-inoculation (DPI). **(A, C)** Representative LM11 fluorescence images at 0 and 7 DPI, respectively. **(B, D)** Quantification of LM11 fluorescence intensity at the corresponding time points. Data represent the mean ± SD, $n$ = 4-5 biological replicates. Student’s t-test at ****$p \leq 0.0001$, ***$p \leq 0.001$, **$p \leq 0.01$, *$p \leq 0.05$.

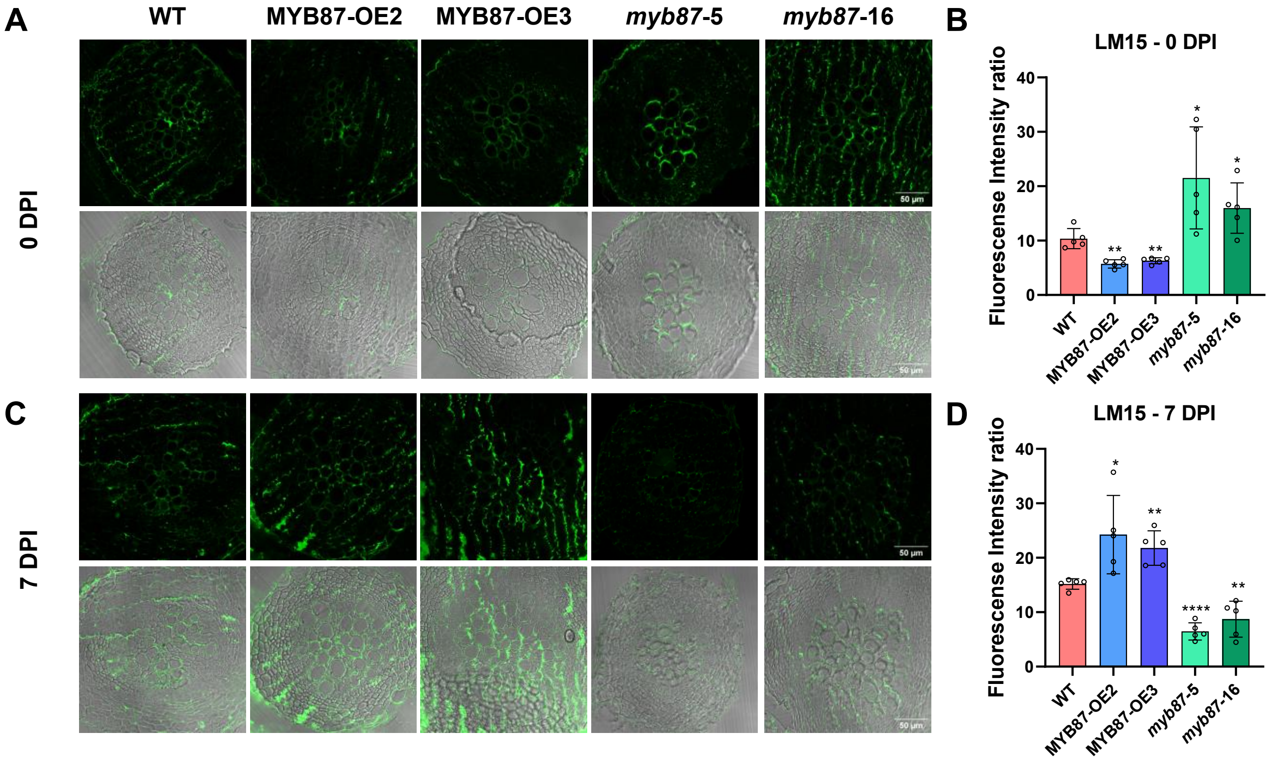



**Supplementary Figure S10. MYB87-dependent changes in xyloglucan labelling during *R. solanacearum* infection.**

**(A–D)** Immunolabeling of xyloglucan in root sections from WT, *MYB87-OE2*, *MYB87-OE3*, *myb87-5*, and *myb87-16* plants using the LM15 monoclonal antibody at 0 and 7 days post-inoculation (DPI). **(A, C)** Representative LM15 fluorescence images at 0 and 7 DPI, respectively. **(B, D)** Quantification of LM15 fluorescence intensity at the corresponding time points. Data represent the mean ± SD, $n = 4$-5 biological replicates. Student’s t-test at ****$p \leq 0.0001$, ***$p \leq 0.001$, **$p \leq 0.01$, *$p \leq 0.05$.

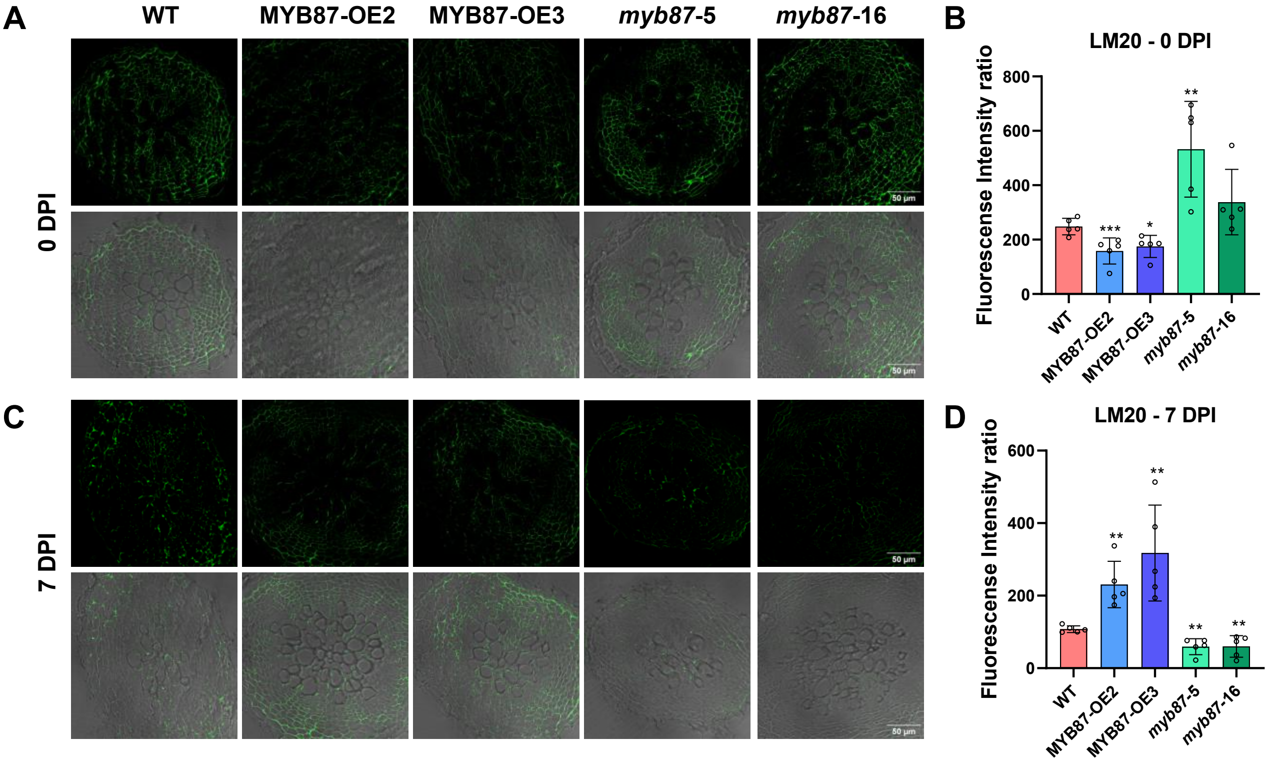



**Supplementary Figure S11. MYB87-dependent changes in homogalacturonan labelling during *R. solanacearum* infection.**

**(A–D)** Immunolabeling of methyl-esterified homogalacturonan in root sections from WT, *MYB87-OE2*, *MYB87-OE3*, *myb87-5*, and *myb87-16* plants using the LM20 monoclonal antibody at 0 and 7 days post-inoculation (DPI). **(A, C)** Representative LM20 fluorescence images at 0 and 7 DPI, respectively. **(B, D)** Quantification of LM20 fluorescence intensity at the corresponding time points. Data represent the mean ± SD, $n$ = 4-5 biological replicates. Student’s t-test at ****$p \leq 0.0001$, ***$p \leq 0.001$, **$p \leq 0.01$, *$p \leq 0.05$.
